# Stage-Specific Hematopoietic Metabolic and Niche Signaling Alterations in Fanconi Anemia from Early Disease to Bone Marrow Failure

**DOI:** 10.64898/2026.12.11.773399

**Authors:** Charmaine Fay Soco, Yan Y. Chan, Sushmita Sen, Hana Willner, Edna Klinger, Rofida Nofal, Maninder Singh, Robertson Parkman, Maria Grazia Roncarolo, Kenneth Weinberg, Matthew Porteus, Alice Bertaina, Rajni Agarwal, Agnieszka Czechowicz

**Author notes:** Correspondence: Charmaine Fay Soco, Ph.D., Division of Hematology, Oncology, Stem Cell Transplantation and Regenerative Medicine, Department of Pediatrics, Stanford University School of Medicine, 240 Pasteur Drive, Biomedical Innovations Building, Rm 2500, Stanford, CA 94304; and Agnieszka Czechowicz, M.D., Ph.D., Division of Hematology, Oncology, Stem Cell Transplantation and Regenerative Medicine, Department of Pediatrics, Stanford University School of Medicine, 240 Pasteur Drive, Biomedical Innovations Building, Rm 2351, Stanford, CA 94304;.

## Abstract

**Background:** Fanconi anemia (FA) is an inherited disorder of DNA repair that often causes progressive bone marrow failure (BMF). Blood counts range from normal to severe cytopenia, but the molecular features accompanying different degrees of BMF have not been described. We characterized these changes across the disease spectrum.

**Methods:** In a cross-sectional study, we examined bone marrow (BM) and blood from 23 FA patients stratified by blood count severity, and from healthy donors. We measured colony-forming capacity, blood immune cell composition, BM plasma protein levels, and single-cell gene expression in BM hematopoietic stem, progenitor and stromal cells.

**Results:** HSC/MPP-intrinsic transcriptional alterations are present in FA patients with normal blood counts, including reduced expression of EGFR ligands (amphiregulin and epiregulin). In patients with more severe cytopenia, HSC/MPP programs for energy metabolism and protein synthesis are decreased while stress signaling is increased. In BM plasma, supportive niche factors, including amphiregulin and epidermal growth factor protein, are decreased in more severe cytopenia groups. Transcriptional differences are detectable in less severe cytopenia groups than soluble BM plasma protein differences. Exploratory analysis indicates altered predicted signaling from HSPCs and MSCs to HSC/MPPs.

**Conclusions:** These findings indicate that BMF in FA involves HSC/MPP-intrinsic alterations detectable in patients with normal blood counts, alongside extrinsic niche-associated changes including BM plasma protein differences in cytopenia groups. Exploratory single-cell analysis additionally suggests coordinated remodeling of BM signaling to HSC/MPPs. This dataset is a resource for hypothesis generation, identifying candidate pathways for validation in larger cohorts and functional studies.

## Introduction

Fanconi Anemia (FA) is a rare genetic disorder in which cells cannot properly repair damage to their DNA, often leading to bone marrow failure (BMF). FA is caused by mutations in any one of 23 genes involved in the FA DNA repair pathway. In most cases, FA is due to biallelic mutations in FANCA (∼60-70%) with other genotypes being less frequent^1,2^. Additionally, disruption of the FA pathway causes genomic instability, leading to congenital anomalies, and increased cancer susceptibility^3^.

Hematopoiesis is maintained by hematopoietic stem and progenitor cells (HSPCs) that are known to decline in FA leading to BMF^4–10^. The BM microenvironment plays a crucial role in regulating hematopoiesis and may contribute to BMF pathogenesis in FA^11–13^. Separately, FA patients exhibit immune abnormalities including reductions in NK cells, B cells, and CD4+ T-cells^14–16^. However, prior studies have largely relied on analyses of peripheral blood (PB) in heterogeneous cohorts, and the relationship between BM dysfunction and FA disease at different BMF severity stages has remained largely undefined.

Moreover, how FA DNA repair defects translate into severe BMF through coordinated changes in hematopoietic transcriptional programs and the BM microenvironment remains incompletely understood, particularly across the full disease spectrum from patients with normal blood counts to those with advanced BMF. Understanding how these alterations emerge and change across disease stages may help distinguish early disease-associated abnormalities from changes accompanying advanced marrow failure. This may have implications for understanding disease biology and consideration of different therapeutic interventions including when to consider gene therapy or allogeneic stem cell transplantation.

To understand how the BM changes as the disease becomes more severe, we analyzed samples from 23 patients, ranging from those with normal blood counts to those with severe marrow failure. We studied the activity of genes in individual blood-forming stem cells and protein levels in the surrounding bone marrow. We present an integrated analysis of proteomic profiles in BM plasma and single-cell RNA transcriptomes of HSPC-enriched and stromal-enriched compartments from FA patients across different stages of cytopenia severity. We focus on FA individuals with FANCA mutations, though we include other FA mutant genotypes as exploratory comparators. Our analysis identifies distinct molecular proteomic and transcriptomic signatures in both HSPCs and the BM microenvironment that correlate with disease-stage, providing a reference for future longitudinal and functional studies. Even in patients with normal blood counts, stem cells showed changes affecting how they use energy, respond to stress, and maintain themselves. Signals that help support these cells were lower in patients with more severe disease. These findings may help indicate disease severity and guide treatment decisions.

## Methods

### Ethics statement for use of patient materials and data

All human subjects research was conducted under protocols approved by the Stanford University Institutional Review Board (IRB# 11062, 34131, 60108, 53083, 62290, 64044). Written informed consent was obtained from all adult participants and from the patents or legal guardians of pediatric participants prior to collection of any samples or data. All research involving human participants, human material, and human data was performed in accordance with the Declaration of Helsinki.

### Patients

FA patients of differing ages, sexes, races and ethnicities, carrying distinct mutations in FANC genes were screened and consented to research studies approved by the Stanford IRB. Our research complies with all relevant ethical regulations. This work was conducted in collaboration with primary care providers, referring subspecialty providers and local subspecialty providers, with patient referrals from across the United States. Patients were selected based upon a FA diagnosis that was determined by abnormal chromosomal breakage studies and mutations in known FANC genes. These were performed by various CLIA-approved laboratories at the preference of the treating providers. BM and PB samples were obtained from patients during routine disease surveillance or prior to receiving HSPC treatment with samples simultaneously collected for both clinical and research testing. Patients were evaluated clinically by Stanford Medicine Children’s Health with PB and BM aspirate and biopsy testing that was performed and subsequent evaluations conducted by the Stanford Pathology laboratories. Patients with myelodysplastic syndrome or acute myeloid leukemia were excluded. Two patients (Pts. 13 and 21) had history of androgen therapy prior to PB and BM collection. One patient (Pt. 9) had a history of corticolsteroid and intravenous immunoglobulin (IVIG). Healthy control BM samples were obtained from residual BM obtained from pediatric patients clinically donating BM for their ill siblings for various indications at Lucile Packard Children’s Hospital Stanford (HD = healthy donors). All patients included in this study had not previously received hematopoietic stem cell transplantation, gene therapy, or other cellular therapies. Samples were stratified as without cytopenia (noBMF), mild, moderate or severe BMF (**Table S1-2**) as determined by the degree of cytopenia based on absolute neutrophil counts, platelet counts and hemoglobin^17^. Patients with suspected residual FA pathway function were labeled as potential “mosaic”^18,19^, defined here as individuals with a subset of HSPCs exhibiting functional FA pathway activity. This classification is supported by prior studies demonstrating that HSPC subpopulations with mitomycin C (MMC) resistance at 10 nM, even in the absence of full correction, can represent functionally relevant corrected clones^18,19^.

### Immunophenotyping by flow cytometry

Samples from PB and BM aspirates were analyzed by flow cytometry. Immune cell subset analysis was performed on PB samples, while CD34⁺ HSPC analysis was conducted only on BM samples. For immune profiling, cells were stained with a multicolor antibody panel. CD34⁺ HSPC analysis was performed using a standardized antibody cocktail (BD Biosciences, Cat# 344563). Flow cytometry was carried out following manufacturer protocols. Data acquisition and analysis were performed at the Clinical Flow Cytometry Laboratory, Stanford Hospital (Palo Alto, CA).

### Colony-forming cell assay

The colony-forming potential of BM HSPCs was assessed as previously described with and without DNA damaging agent MMC^20^. Red blood cells were depleted from fresh whole BM aspirates using red cell lysis buffer (eBioscience, San Diego, CA). Cells were then plated at densities of 2×10⁴ or 2×10⁵ cells per well in methylcellulose medium (H4034 Optimum, Stem Cell Technologies, Vancouver, Canada) either alone or supplemented with 10 nM or 50 nM mitomycin-C (MMC; MilliporeSigma, Burlington, MA). Colonies were quantified on day 14 using an automated colony counter (StemVision™, Stem Cell Technologies), with manual verification for accuracy. Reported values represent the average of three technical replicates per sample. MMC resistance was calculated as the ratio of colony numbers in treated versus untreated conditions.

### Proteomics assay

BM plasma was isolated from BM aspirates by centrifugation at 500×g for 5 minutes at room temperature. The supernatant was collected and immediately stored at -80°C until proteomic analysis. BM plasma samples were thawed on ice and diluted 1:1 (v/v) with 1× phosphate-buffered saline (PBS). All assays were conducted at the Human Immune Monitoring Center (Stanford University, Stanford, CA). Healthy control samples were included for comparative analysis with FA patient samples. Proteomic profiling was performed using the Alamar NULISA seq inflammation panel targeting 250 analytes ^21^. Differentially abundant proteins were considered significant at p < 0.05 after Bonferroni correction for multiple testing. Differentially abundant proteins (adjusted p-value < 0.05, |log2FC| > 0.5) were subjected to pathway enrichment analysis using ReactomePA and clusterProfiler. Protein identifiers were mapped to Reactome pathway annotations; over-representation analysis was then performed using hypergeometric testing with Benjamini-Hochberg correction for multiple comparisons. Pathways with adjusted p-values < 0.05 were considered significantly enriched. Protein-protein interaction networks were constructed using STRING database with medium to high confidence interactions (medium score >0.4 and high score >0.7). Disconnected nodes were excluded and the remaining network was partitioned into seven nodes by k-means clustering.

### Soluble EGFR quantification

Soluble EGFR (sEGFR) levels in BM plasma were quantified by single-plex EGFR in Luminex (Thermo-Fisher, Procarta-Plex EPX010-12418-901), performed by Stanford Human Immune Monitoring Core according to the manufacturer’s protocol. BM plasma samples, collected and stored as described above, were submitted to the core for analysis. sEGFR concentrations (ng/mL) were interpolated from a standard curve generated from the assay’s manufacturer-provided standards. Statistical comparisons between healthy controls and FA severity groups were performed using a two-tailed Mann-Whitney U test.

### Single-cell RNA-seq (scRNA-seq) library preparation

Fresh BM aspirate and BM core biopsies collected from patients were processed and enriched by lineage-depletion for HSPCs and stromal cells. Fresh BM aspirates were treated with RBC Lysis Buffer (eBioscience, San Diego, CA), followed by washing and resuspension in PBS with 2% FBS. Lineage-negative HSPCs were then enriched using the EasySep™ Human progenitor cell enrichment kit with platelet depletion (Cat. #19356, Stemcell Technologies) according to the manufacturer’s protocol. BM biopsy core tissue samples were mechanically dissociated and enzymatically digested using collagenase and DNase. BM aspirates were available from most patients, and on occasion, BM core tissue biopsies were also available and counted as an independent sample for analysis. When available, stromal cells from BM biopsy core tissue samples were mechanically dissociated and enzymatically digested using collagenase and DNase. The RosetteSep™ human mesenchymal stem cell enrichment cocktail (Cat. #15168, Stemcell Technologies) was used for further enrichment of stromal cells. Enriched BM lin-depleted HSPCs or stromal cells were processed for single-cell RNA sequencing using the 10x Genomics Chromium platform performed by the Genomics Core (Stanford University, Stanford, CA). A total of 23 BM lineage-depleted samples were analyzed, including healthy controls (n=3), FANCA patients stratified by disease severity (noBMF n=2, mild n=3, moderate n=4, severe n=4), and additional FA genotypes (FANCCm n=1, FANCGm n=1, FANCGs n=1, FANCIs n=1, FANCA mosaic n=1, BRCA2 n=2). One FANCG patient was sampled at two time points: one sample (FANCG) was collected when the patient had mild cytopenia, and another when the patient had severe cytopenia. The two samples were analyzed separately. In parallel, 3 BM stromal cell samples were analyzed, derived from FANCCm (n=1), FANCA severe (n=1), and FANCIs (n=1). Sequencing libraries were prepared using the 10x Chromium Next GEM Single Cell 3’ Gene Expression v3.1 Reagent Kit and sequenced on an Illumina Novaseq 6000 sequencing platform with minimum target depth of 30,000 reads per cell (Sequencing Genomics Core, Stanford University).

### Single-cell RNA-seq data processing

Raw sequencing data was aligned to the human reference genome (GRCh38/hg38) using Cell Ranger with default parameters. Pipelines used for scRNA-seq analysis, includes Seurat^22^, scmap^23^, SCENIC^24^ and CellChat^25^. Single cell RNA-sequencing data were processed using Seurat v4 with standard quality control filtering (450 - 5000 genes per cell, <8% mitochondrial expression) followed by canonical correlation analysis-based integration. Cell type identification employed reference mapping approach using scmap with a reference BM atlas^26^, implementing correlation-based scoring rather than simple k-nearest neighbor classification. For each query cell, correlation coefficients between query and reference neighbors were computed to generate quantitative confidence scores, projected cells into reference space, and assigned cell types based on consensus among high-correlation neighbors.

### Differentially expressed genes and pathway analysis

For each cell type of interest, expression counts were aggregated by sample identity to create pseudobulk profiles, avoiding pseudoreplication artifacts inherent in single-cell data. Differential expression testing was performed using DESeq2, which models count data using a negative binomial distribution and accounts for overdispersion commonly observed in RNA-seq data. Quality control filters were applied to ensure robust statistical testing: samples were required to contain a minimum of 2 cells per cell type, and cell types were only analyzed if they were present in at least 2 samples per experimental condition. No additional low-count filter was applied before DESeq2. Statistical significance was assessed using the Wald test with Benjamini-Hochberg correction for multiple testing. Genes with adjusted p-values (padj) < 0.05 were considered significantly differentially expressed. Throughout, statistical significance refers to Benjamini-Hochberg-adjusted P<0.05 unless another correction is stated. Where few or no genes or pathways passed correction, those with nominal (adjusted) P <0.05 are shown as exploratory candidates. This is indicated in the corresponding figure legends and these results are described in the text as nominally significant rather than significant. For comparisons of unique and shared genes across severity groups in LMPPs, differential expression was tested at the cell level (Wilcoxon rank-sum test, Bonferroni-adjusted) and are exploratory. Due to limited HSC/MPP recovery in severe FA samples, formal differential expression and pathway enrichment analyses were restricted to noBMF, mild, and moderate disease stages for this compartment; severe samples were included for qualitative comparison where appropriate. In other cell types, severe FA samples contained larger number of cells for pseudobulk differential expression analysis. Gene set enrichment analysis was performed on pre-ranked gene lists from the pseudobulk DESeq2 results. For Hallmark gene sets (MSigDB), fgsea was run with 1,000 permutations on genes ranked by -log10(adjusted P), given a positive value for genes with higher expression in FA and a negative value for genes with lower expression. For KEGG pathways, gseKEGG from clusterProfiler was run on genes ranked by log2 fold change, using KEGG annotations retrieved at the time of analysis, with a Benjamini-Hochberg-adjusted P<0.05 threshold. Fig 4b displays selected Hallmark pathways with bar color indicating adjusted P.

### Pathway module score analysis

Curated gene sets representing key biological pathways relevant to FA pathophysiology were analyzed using Seurat’s AddModuleScore function. Prior to module score calculation, gene sets were filtered to retain only genes present in the single-cell dataset. Module scores were computed using Seurat’s AddModuleScore function with default parameters. Gene sets were assembled from KEGG, Reactome and MSigDB Hallmark gene sets and the literature (**Table S3**). These comprised of the following: apoptosis regulators, glycolysis and oxidative phosphorylation genes, metabolic regulators (fatty-acid oxidation, autophagy and mitochondrial genes), translation machinery, JAK-STAT and MAPK pathway components, EGFR ligands, receptors and response genes, NOTCH1 signaling components (subset of Reactome Signaling by NOTCH1, R-HSA-1980143), MYC-associated regulators (subset of Reactome NOTCH1 intracellular domain regulates transcription, R-HSA-2122947), the complete Reactome p53-dependent G1 DNA damage response gene set (R-HSA-69563), and G0 cell cycle-associated genes. Cells were classified by disease severity (healthy pediatric donor = HDPed, noBMF, mild, moderate, severe) based on clinical phenotype, and pathway activity was compared across severity groups using Wilcoxon rank-sum tests with cells as observations. P values were Benjamini-Hochberg-adjusted across all pairwise group comparisons, and significance marks indicate comparisons with healthy controls. Statistical significance was defined as adjusted p < 0.05, and results were visualized using dot plots showing mean pathway scores ± standard error of the mean. Single-cell analyses included 2-4 patients per FANCA severity group, and HSC/MPP numbers were low in some groups. Module-score, regulon and some differential expression analyses treat cells as independent observations and may therefore overstate statistical certainty; borderline results in small groups are sensitive to analysis parameters, and genes or pathways reaching only nominal significance are presented as exploratory candidates.

### Transcriptional regulatory network

Processed single-cell RNA sequencing data was analyzed using the SCENIC pipeline (version 1.3.1). Key modifications to the standard protocol included: (1) manual curation of the transcription factor database to remove incorrectly annotated non-transcription factors (ribosomal proteins, housekeeping genes, and membrane proteins) from the default motifAnnotations hgnc v9 database; (2) disease group-specific analysis with quality control filtering requiring ≥5 cells per group and ≥3 total gene counts; (3) regulon size filtering (3-500 target genes) and binary activity classification using the 75th percentile AUC threshold; and (4) confidence stratification based on regulon presence across disease groups (high: 5/5 groups, moderate: ≥4/5 groups, exploratory: ≥3/5 groups). Statistical analysis employed linear regression modeling with cells as observations and disease severity as an ordinal predictor (HDPed=1 to severe=5), requiring minimum thresholds of ≥3 groups and ≥10 total cells per regulon. The plot subtitle reports Pearson r, model R², and the p-value for the slope term testing whether regulon activity changes linearly with severity. P-values were adjusted for multiple testing across regulons using Bonferroni correction.

### Cell-cell communication analysis

Cell-cell communication analysis was performed using the CellChat (version 2.1.2) R package to infer and quantify intercellular communication networks from single-cell RNA sequencing data. The CellChatDB human database (version 2.0) containing ligand-receptor interactions, co-factors, and signaling pathway annotations was used as reference. Single-cell expression matrices were preprocessed by normalizing gene expression data and identifying significantly variable ligand-receptor pairs with expression above baseline thresholds (>10% of cells in at least one cell type). Communication probability between cell types was calculated using the expression levels of ligands in sender cells and receptors in receiver cells, with statistical significance determined through permutation tests (n=100). Only interactions with communication probability > 0.05 and p-value < 0.05 were retained for downstream analysis.

### Statistical analysis

Data was graphed and analyzed using GraphPad Prism software version 9 (Boston, MA) unless otherwise indicated. Statistical analyses for computational workflows were performed using methods implemented in the respective software packages. Details of statistical tests utilized are described in Figure legends.

## Results

### HSPC depletion and impaired clonogenic potential correlate with cytopenia severity

To understand FA disease pathobiology associated with cytopenia severity in patients, we collected and analyzed PB and BM HSPCs from 23 patients with varying FANC genotypes with this cohort consisting mostly of patients with FANCA mutations (n=16) (**Table S1-2, Figure S1, Figure 1a**). We observed decreased BM cellularity with lower total CD34+ counts and CFC activity in FA patients compared to healthy controls, which was most pronounced in the moderate to severe FA groups (**Figure 1b-c**). Functional assessment of HSPC sensitivity to DNA damaging agents verified FA diagnosis and further distinguished genotype-specific responses (**Figure 1d**). FA patients across all cytopenia severities showed consistent MMC sensitivity at both concentrations, indicating fundamental DNA repair deficiency. In contrast, the biallelic BRCA2/FANCD1-mutated and potential mosaic FA patients^18^ generated colonies at lower MMC concentrations (10 nM), suggesting retained DNA repair capacity or alternative compensatory mechanisms. This protective effect was largely overcome at higher MMC concentrations (50 nM), though mosaic patients maintained slightly better colony formation compared to biallelic BRCA2/FANCD1-mutated patients.

**Figure 1:**
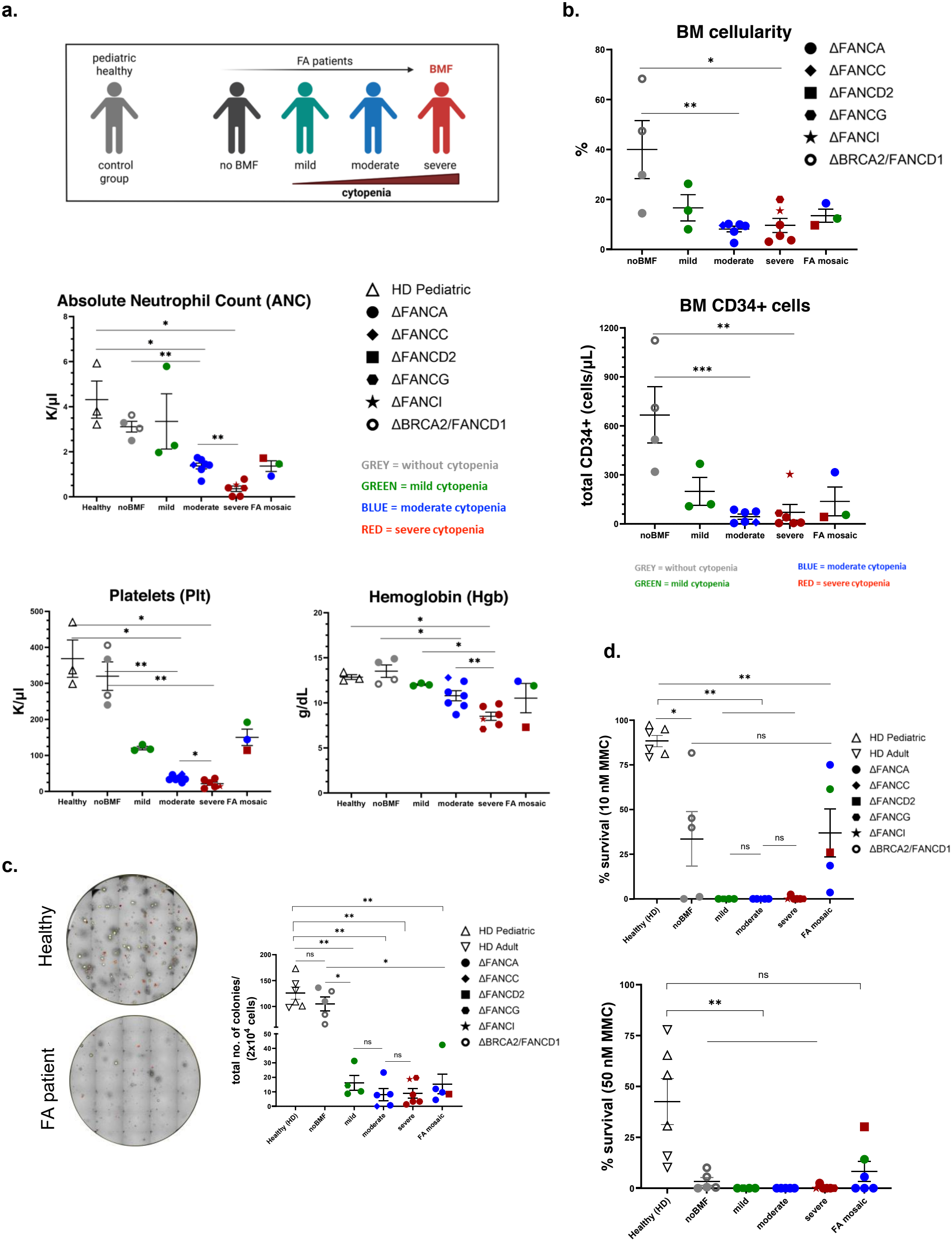
Patients with BMF show reduced blood counts and BM HSPC frequency. **a.** FA patients were stratified into severity groups noBMF (n=4), mild (n=3), moderate (n=7), severe (n=6) or FA mosaic (n=3) based on peripheral blood counts (absolute neutrophil counts (ANC), platelets, and hemoglobin (Hgb)). Mosaic patients (n=3) were identified by mitomycin C (MMC) resistance in BM HSPCs at 10 nM MMC exposure. Healthy pediatric (n=3) samples were included as controls. Multiple samples per patient were analyzed separately (one mosaic FA patient: two samples at the same cytopenia level; one FANCG patient: mild and later severe cytopenia; one FANCA patient: two time points, both in moderate cytopenia). **b.** BM analysis revealed decreasing cellularity and CD34⁺ HSPC enumeration correlating with increasing cytopenia severity. One patient in the moderate group was not included in this plot. **c.** Colony-forming unit (CFU) assay measuring clonogenic progenitor capacity. FA patients with cytopenia show significantly reduced colony formation compared to FA noBMF patients and healthy controls, indicating impaired progenitor function. One mild and one mosaic patient each had two independent collections plotted. One patient in the moderate group had no CFC assay available. **d.** Functional assessment of DNA damage response revealed differential sensitivity to MMC. (A-C) Mann-Whitney tests (two-sided) were used to compare between all groups. *P<0.05, **P<0.01; ns, not significant.

### Signaling imbalance in the BM microenvironment that worsens with disease severity

Given that signaling in the BM microenvironment could impact the molecular programs of HSPCs and disrupt hematopoiesis, we conducted proteomic profiling of the soluble factors in the BM plasma of FA patients compared to healthy controls. PCA showed that samples from healthy controls clustered closely with FA noBMF in the lower quadrants, while FA patients with different degrees of cytopenia clustered away and were distinctly in the mid to upper quadrants, reflecting a different cytokine expression pattern associated with disease state (**Figure 2a**). While we did not observe significant changes in noBMF patients, differentially abundant protein analysis identified down-regulated proteins in mild FA groups that persisted through severe cytopenia when compared to healthy (**Figure 2b**). EPO and FLT3LG were significantly upregulated proteins, and other proteins relating to hematopoiesis also showed patterns of dysregulation possibly representing compensatory mechanisms attempting to stimulate hematopoiesis in the failing BM environment (**Figure 2b, Figure S2**). Proteomic network analysis of the differentially abundant proteins across FA groups (mild, moderate and severe) resolved seven interaction clusters by k-means comprising cytokine receptors, TNF superfamily ligands and receptors, TLR-associated signaling components and growth factors (**Figure 2c**). Nearly all network members were reduced in protein abundance in FA with BMF relative to healthy controls. The number of differentially abundant proteins differed across cytopenia severity groups with 9 in mild, 28 in moderate, and 49 unique proteins in severe disease indicating a stage-associated dysregulation (**Figure 2b**, **2d**). In mild FA disease, the earliest affected signaling pathways included MAPK signaling, PI3K-Akt signaling, and Ras signaling pathways. The moderate and severe groups included these along with components annotated to JAK-STAT and IL-17 signaling and a broader set of cytokine receptors. Moreover, ANGPT1, TGFB1, OSM, and PDGFB were lowest in severe cytopenia and intermediate in milder groups, consistent with stage-associated reduction in supportive signaling associated with HSC quiescence and stromal support^27–35^ (**Figure 2e**). HGF, FGF2, AREG, and EGF, which also play important roles in hematopoiesis^36–42^, followed similar declining patterns. These data indicate dysregulated BM signaling in FA cytopenia.

**Figure 2:**
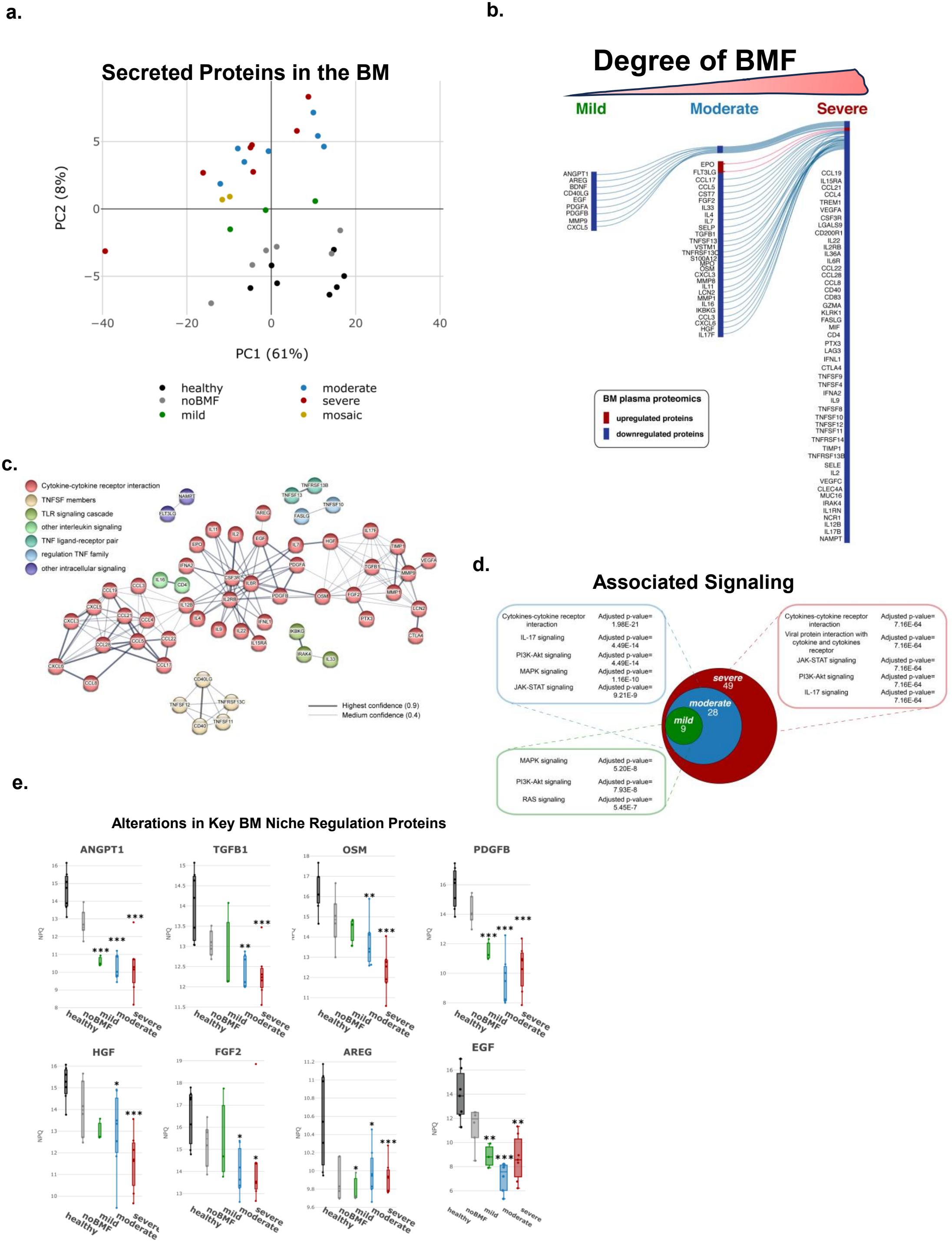
Early niche-driven cytokine suppression in mild cytopenia is more pronounced in severe BMF. **a.** Principal component analysis (PCA) of BM plasma proteome across disease severity groups (FA noBMF (n=6), FA mild (n=3), FA moderate (n=7), FA severe (n=7)) and healthy pediatric individuals (n=7). Two noBMF patients, and one severe patient each had two independent collections plotted. **b.** Flow diagram showing differentially expressed proteins comparing cytopenic FA patients to healthy pediatric controls across disease severity stages. **c.** STRING database network analysis of differentially expressed (DE) proteins. Line thickness indicates interaction confidence (dark lines: 0.9, light lines: 0.4). **d.** Pathway enrichment analysis across FA severity groups showing affected signaling pathways in mild, moderate, and severe disease states. **e.** Expression profiles of select BM niche regulators across disease severity groups. Statistical significance: *P < 0.05, **P < 0.05, ***P < 0.005 compared to healthy controls. NPQ as normalized protein quantification.

### Perturbed transcriptional profiles reveal metabolism impact and pathway remodeling during FA BM failure

To understand the molecular changes associated with disease severity, we enriched for HSPCs in the BM by lineage depletion (including stromal enrichment when available) and analyzed these cells by scRNA-seq. We defined HSPCs broadly to include HSPCs from multipotent to early lineage-restricted stages (including early B-cell progenitors such as Pro-B and small pre-B cells). Only patients with FANCA mutations were compared in FA noBMF, mild, moderate, and severe cytopenia and patients with other FANC mutations were analyzed separately. UMAP representation shows enrichment of HSPCs/stromal in our scRNA-seq from FA and healthy pediatric BM samples (**Figure 3a, Figure S3**). HSCs and MPPs were represented as a single HSC/MPP subset, consistent with a grouping in a previously reported human BM transcriptomic atlas^26^. We interpret these analyses as HSC/MPP-associated rather than definitive HSC-specific transcriptional changes, with cell numbers provided (**Figure S3**).

**Figure 3:**
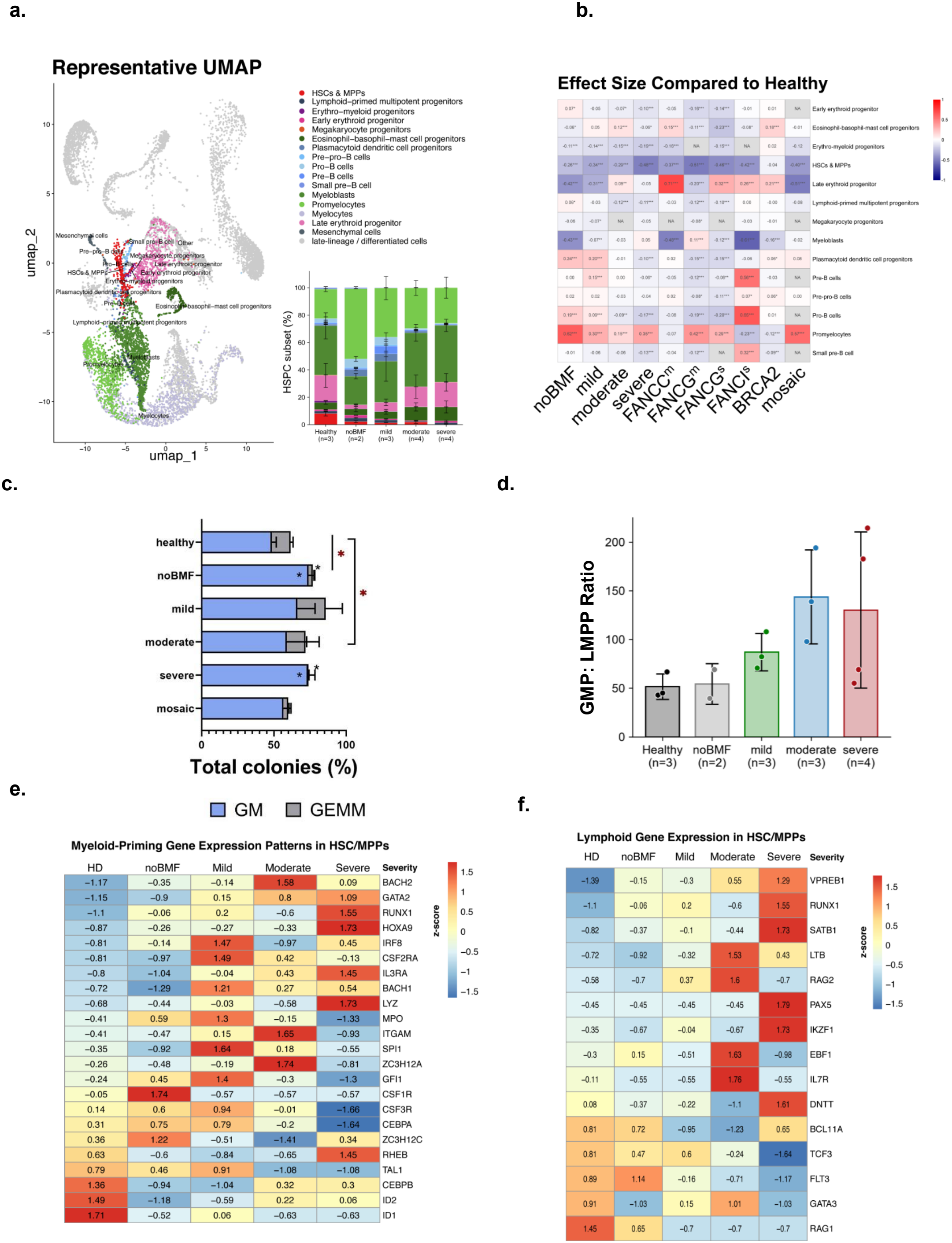
Hematopoietic stem cell depletion and transcriptional priming toward myeloid differentiation in FA patients with cytopenia. **a.** UMAP visualization of 96,858 BM HSPC-enriched cells from FA patients (n=20 independent collections from BM lineage-depleted or BM stroma) and 10,482 healthy controls (HD, n=3) analyzed by scRNA-seq. Cell types were annotated based on a reference map^45^. **b.** Heatmap showing effect sizes (Cohen’s h) for differences in HSPC proportions across FA disease severity states (noBMF, mild, moderate, and severe) and other FANC genetic subtypes relative to healthy controls. One FANCG patient was sampled at two time points: one sample was collected when the patient had mild cytopenia, and another when the patient had severe cytopenia. The two samples were analyzed separately. Statistical significance was determined using Fisher’s exact test with Benjamini-Hochberg correction for multiple comparisons. Effect sizes and tests were calculated from cells pooled per group. *Adjusted P < 0.05, **P < 0.01, ***P < 0.001. **c.** Bar graph showing myeloid progenitor analysis by colony forming cell (CFC) assays across disease groups. Data represent mean ± SEM. **d.** Bar graph displaying GMP:LMPP progenitor ratios calculated from scRNA-seq cell counts across disease severity states. Bars show the mean and error bars the SD of per-patient ratios. GMP populations included in the calculations were myeloblasts, eosinophil-basophil-mast cell progenitors, monocyte-like blasts, immature-like blasts, promyelocytes and myelocytes. Values varied between patients and were not tested statistically given the small group size. **e.** Heatmap showing expression of genes associated with myeloid commitment lineage-specific genes in HSC/MPPs. **f.** Heatmap showing expression of genes associated with lymphoid commitment lineage-specific genes in HSC/MPPs. Healthy abbreviated as HD. Superscript m=moderate, s=severe cytopenia.

Concordant with the BM CD34+ immunophenotyping (**Figure 1b**), the proportion of HSC/MPPs was lower in FA patients compared to healthy controls by scRNA-seq (**Figure 3a**). In addition to comparing proportional frequencies of HSPC subsets across FA groups, we calculated effect sizes (Cohen’s h) relative to healthy controls to quantify the magnitude of differences across disease stages and genotypes independently of sample size. This analysis showed reduced HSC/MPPs proportions across disease stages, with the greatest reduction in severe FA (**Figure 3b**). To identify biological pathways differentially enriched in FA HSPCs in the absence of cytopenia, we performed Reactome pathway analysis. Reactome pathway analysis comparing noBMF FA patients to healthy controls revealed significant enrichment in translation-related pathways, including nonsense-mediated decay, eukaryotic translation initiation, elongation, and termination (**Figure S4a**). Pathway network visualization showed strong interconnections between translation and ribosomal nodes, including GTP hydrolysis and 60S subunit joining 40S subunit formation, and peptide chain elongation (**Figure S4b**). Neutrophil degranulation and ROBO receptor signaling were also significantly enriched. These findings are consistent with the possibility that translational and signaling programs are already altered in FA patients before the onset of cytopenia, though longitudinal studies are needed to establish temporal relationships to disease progression.

Following our observations of a relative shift toward myeloid (CFU-GM) and multi-lineage (CFU-GEMM) colony formation (**Figure 3c**), we sought to understand how these functional changes correspond to lineage-specific transcriptional programs using scRNA-seq. This analysis provided transcriptional context for the HSC/MPPs alterations and colony-forming patterns observed across disease stages. The GMP:LMPP ratio was on average higher in cytopenia groups than in healthy indicating greater relative representation of myeloid progenitors in cytopenia groups (**Figure 3d, Figure S5a**). Upstream, the HSC/MPPs showed upregulation of key myeloid transcription factors and lineage-specific genes, even before full commitment, which may indicate a primed state toward specific myeloid trajectories^43^ (**Figure 3e, Figure S5b**). To determine if these lineage-associated changes translate to clinical perturbations, we examined peripheral lymphocyte populations. In contrast to the myeloid-associated transcriptional changes observed across FA groups, lymphoid commitment genes became highly expressed in moderate and severe BMF stages, despite lower lymphoid representation in the PB (**Figure 3f, Figure S5c, Figure S6**). This analysis reveals a stage-associated depletion of mature lymphoid cells with the lowest levels observed in patients with severe cytopenia. The reduction in pro-B and pre-B cells (**Figures 3a**, **3b**) was accompanied by lower naive B cells in PB, which may contribute to reduced primary immune responses and could help explain the previously reported reduction in serum IgM, while IgG levels remain relatively preserved^16^. It is plausible that B-cell insufficiency may impair pathogen clearance and infection control, potentially contributing to chronic inflammatory responses that may exacerbate HSC stress and contribute to BMF.

Differential expression analysis of HSC/MPPs revealed distinct signatures associated with FA disease severity compared to healthy controls. HSC/MPPs exhibited a transcriptional state characterized by reduced expression of mitochondrial, biosynthetic, RNA-processing, and cellular protection programs in pooled cytopenia groups (mild, moderate, and severe). In parallel, genes associated with HSC/MPP state and maintenance were reduced, consistent with reduced stem cell fitness in the setting of BMF (**Figure 4a, Figure S7**). Pathway enrichment analysis of differentially expressed genes in the combined cytopenic FA group highlighted significant upregulation of IL6-JAK-STAT3 signaling, alongside significant downregulation of oxidative phosphorylation, DNA repair, MYC targets (Hallmark MYC TARGETS V1), and other transcriptional programs associated with proliferative and biosynthetic capacity (**Figure 4b**). To resolve severity-associated differences, we compared transcriptional alterations across FA disease stages relative to healthy controls. This identified signatures distinguishing severity groups, consisting of reduced expression of oxidative phosphorylation (MT-CO1) and ribosomal (RPL5) genes, alongside increased expression of stress MAPK (MAPK14), ER stress (ERN1), and DNA damage response (ATM) programs. These differences were more pronounced in moderate samples and directionally conserved in severe samples (**Figure 4c**), with similar dysregulation observed across other FANC genotypes (**Figure S8**). Gene set enrichment analysis (GSEA) revealed coordinated pathway-level shifts: noBMF HSC/MPPs showed negative enrichment of NF-κB–associated programs (**Figure 4d**); mild FA showed negative enrichment of ribosomal and translational programs (**Figure 4e**); moderate cytopenia showed suppression of ribosomal programs together with downregulation of oxidative phosphorylation (**Figure 4f**). We next examined lymphoid multipotent progenitors (LMPPs) and eosinophil-basophil-mast cell progenitors (EoBMPs), whose proportions differed across groups (**Figure 3a-b**), and which prior studies have linked to FA dysfunction. LMPPs showed a distinct transcriptional signature (**Figure S9a**), with upregulation of cell cycle regulators (AURKA, AURKB, PLK1, TOP2A) and differential expression of lineage transcription factors (ID2, LEF1), signaling molecules (NOTCH1, TGFB1), and surface markers (CD96, ITGA4). Across FA groups and genotypes, most uniquely altered genes were identified in the noBMF group (**Figure S9b-d**), indicating that LMPP transcriptomic differences are present in samples without observable cytopenia. In parallel, BM niche factors supporting lymphopoiesis (IL7, TNFSF13, IKBKG, IL11) were moderately lower in noBMF and significantly lower in groups with greater cytopenia severity (**Figure S9e**). Differential gene expression analysis in eosinophil-basophil-mast cell progenitors (EoBMPs) revealed significant transcriptional remodeling, with pathway analysis highlighting upregulation of oxidative phosphorylation, p53 pathway, interferon alpha response, and DNA repair mechanisms (**Figure S10a-b**). Comparisons across FA severity groups identified differentially expressed genes between mild, moderate, and severe disease (**Figure S10c**), including altered expression of specific genes related to oxidative metabolism and stress response. The heatmap of selected genes across disease severity demonstrated patterns of altered metabolism, with dysregulated expression of oxidative phosphorylation components such as ATP5F1A, COX5A, and NDUFB3 (**Figure S10d-e**). Interestingly, IL2/STAT5 signaling was downregulated in these populations. Assessment of EoBMP-specific genes revealed preserved expression of lineage markers and adhesion molecules across disease states, with limited changes in inflammatory mediator production across severity groups (**Figure S10f**).

**Figure 4:**
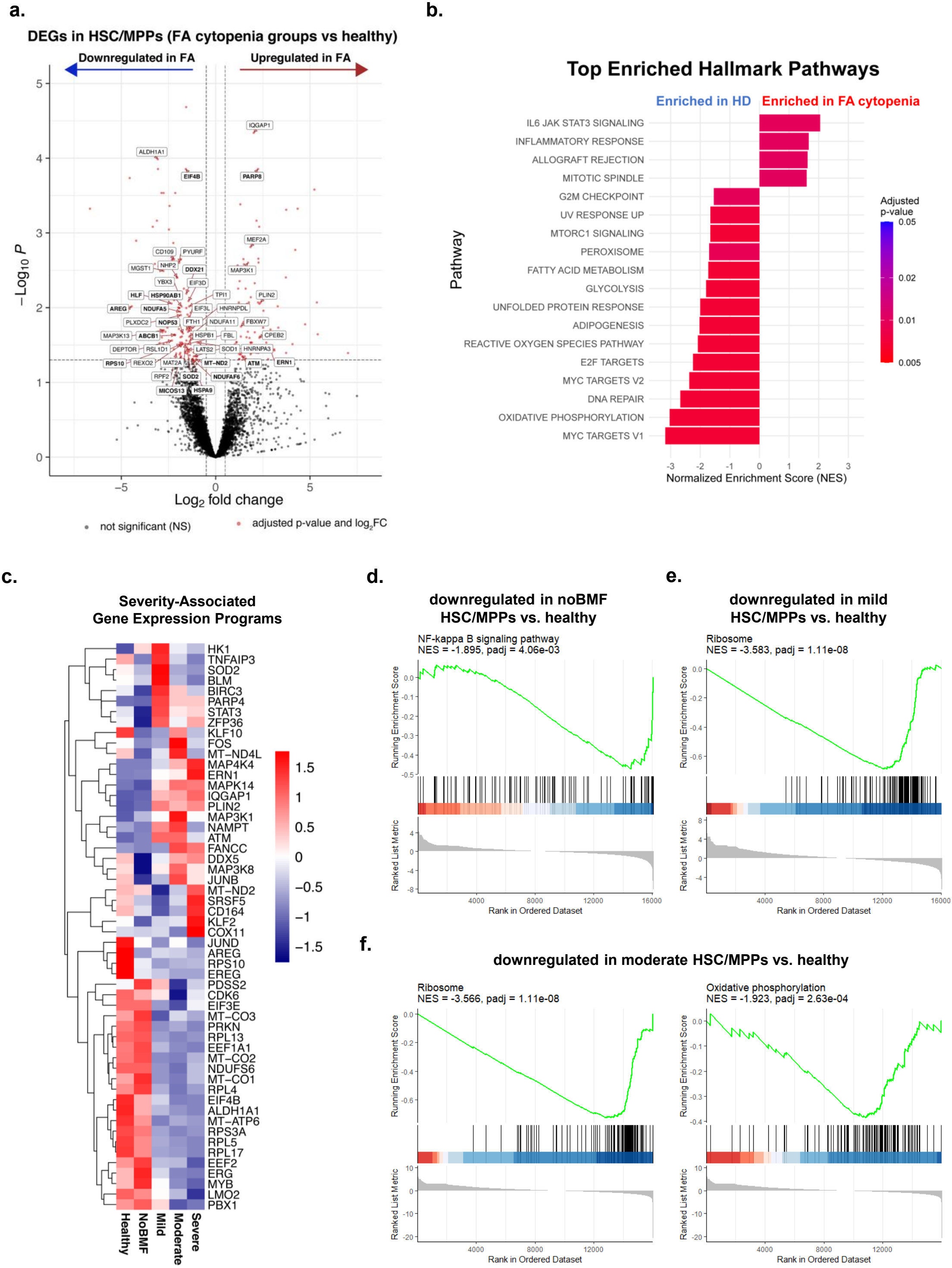
Inflammatory activation and metabolic, stress response, and ribosomal dysregulation in HSC/MPPs across cytopenia severity in FA-A patients. **a.** Volcano plot of differentially expressed genes (DEGs) in HSC/MPPs from patients with FANCA mutations with varying degrees of cytopenia versus healthy controls. Red denotes significant p-value and log2FC. Bolded genes denote representative, pathway-anchoring genes selected to illustrate major transcriptional programs altered in cytopenic FA HSC/MPPs, including intrinsic stress and DNA damage response, mitochondrial function and redox defense, biosynthetic and ribosomal capacity, and HSC state and regenerative signaling. Pseudobulk DESeq2 (Wald test) was used to compare FA cytopenia with healthy controls. Genes marked in red have Benjamini-Hochberg (BH)-adjusted P<0.05 and |log2FC|>0.5 **b.** Pathway analysis showing enriched pathways from DEGs comparing FA patients with cytopenia versus healthy controls. Pre-ranked GSEA of Hallmark gene sets used fgsea (1,000 permutations). Bars show normalized enrichment score (NES) and color shows BH-adjusted P. **c.** Heatmap showing severity-associated transcriptional alterations in HSC/MPPs (e.g. SOD2, JUND, RPS10, ATM) across FA disease stages compared with healthy controls. Genes had adjusted P<0.05 by pseudobulk DESeq2 in noBMF, mild or moderate vs healthy; the severe column is shown for comparison only and was not used to select genes. **d-f.** Pre-ranked GSEA of KEGG pathways with genes ranked by log2FC. Pathways are displayed with normalized enrichment score (NES), and BH-adjusted P are shown in each panel.

To investigate the relationship between FA-associated signaling pathways and disease severity, we constructed curated gene sets of pathway components and associated gene^44–48^ regulators and quantified their relative expression across patient groups (**Table S3**). Though not a direct measure of pathway activation, the module scores reflect expression of these components. Apoptosis pathway scores were significantly upregulated in mild and moderate FA compared to healthy controls, concurrent with marked downregulation of oxidative phosphorylation, metabolism, and translation pathways in HSC/MPPs (**Figure 5a**). Translation module scores were significantly reduced across all FA cytopenia groups relative to healthy controls, consistent with reduced protein biosynthetic capacity. Stress-responsive signaling components were upregulated in FA HSC/MPPs, with JAK-STAT and MAPK pathway scores significantly increased (**Figure 5b**), which may reflect heightened cellular stress responses. Given the reduction of EGFR ligands AREG and EREG in FA HSC/MPPs, we assessed select genes associated with the EGFR pathway. The EGFR signaling module score was significantly reduced in FA HSC/MPPs compared to healthy controls across all severity stages (**Figure 5c**). This was corroborated by our proteomic analysis demonstrating reduced AREG and EGF protein levels in BM plasma compared to healthy controls (**Figure 2e**). This finding was further supported by an independent assay measuring soluble EGFR, a plasma marker reflecting shed EGFR ectodomain, which was significantly reduced in patients with moderate cytopenia compared to healthy controls (**Figure S11**). While not a direct measure of receptor-level signaling, these results are consistent with reduced EGFR pathway activity alongside the ligand reduction in AREG and EGF. The NOTCH1 signaling module score was significantly upregulated in most FA groups compared to healthy controls (**Figure 5d**). A curated module of NOTCH/RBPJ transcriptional complex components and co-activators that regulate MYC transcription, together with MYC itself, showed increased expression with increasing disease severity (**Figure 5e**). In contrast, MYC target genes were downregulated in FA HSC/MPPs with cytopenia relative to healthy controls (**Figure 4b**). This uncoupling of regulator from target gene expression was accompanied by reduced expression of the p53-dependent G1 DNA damage response gene set, consistent with the broader reduction in biosynthetic programs. In line with these stress-associated transcriptional changes, G0/quiescence-associated gene scores slightly increased with disease severity (**Figure 5f**). Unbiased GSEA of KEGG pathways on the full transcriptome ranked by differential expression magnitude identified coordinated downregulation of energy-production and biosynthetic pathways in FA cytopenia groups, including ribosome biogenesis, protein export, DNA repair pathways, proteasome function, RNA degradation, and RNA polymerase. In parallel, cytokine-cytokine receptor interaction and extracellular matrix-related processes including protein digestion and absorption, cell adhesion molecules, and ECM-receptor interaction in FA cytopenia versus healthy controls (**Figure 5g, Figure S7a-b**). These data support a model in which energetic insufficiency and biosynthetic constraint may limit output in FA HSC/MPPs, warranting further validation through functional metabolic assays.

**Figure 5:**
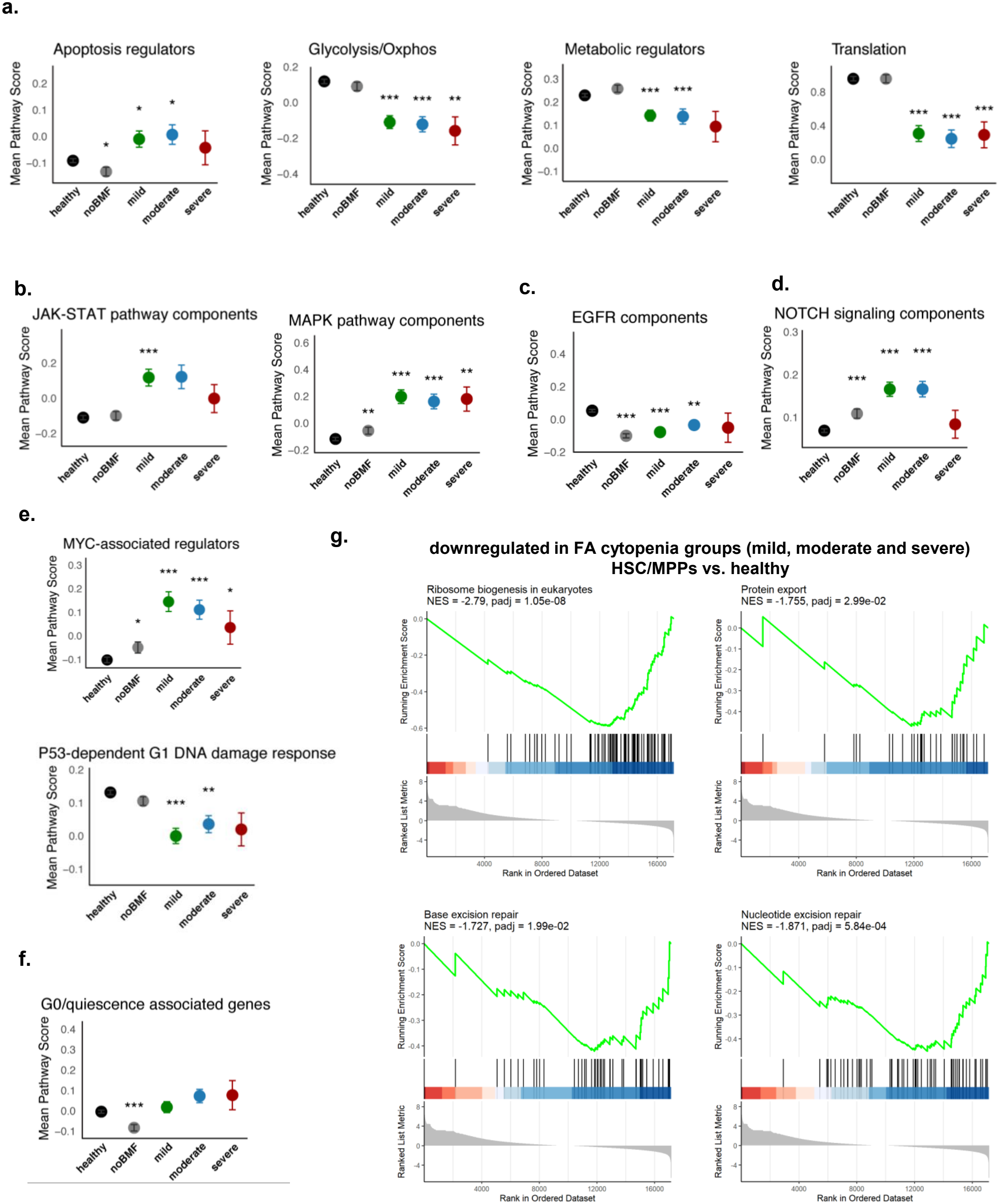
Expression of curated metabolic, translation, stress-signaling and regulatory gene sets in HSC/MPPs across FA-A cytopenia severity. Module scores for curated gene sets (Table S3) involved in a. cellular processes, b. stress signaling, c. EGFR components, d. NOTCH1 signaling components, e. regulators of cellular homeostasis, and f. G0/quiescence-associated genes in HSC/MPPs from healthy donors and FANCA with noBMF, mild, moderate, and severe disease. Data are mean ± SEM across cells. Module scores in each group were compared with healthy controls using two-sided Wilcoxon rank-sum tests with Benjamini-Hochberg (BH) correction. *Adjusted P<0.05, **adjusted P<0.01, ***adjusted P<0.001. g. Pre-ranked GSEA of KEGG pathways with genes ranked by log2FC, comparing FA cytopenia (all in mild, moderate and severe) with healthy donors. Pathways are displayed with normalized enrichment score (NES), and BH-adjusted P are shown in each panel.

Building on these observations, we next investigated how transcription factor activity in HSC/MPPs is altered with disease severity using SCENIC analysis to resolve lineage- and metabolism-specific regulatory shifts. Transcription factors associated with myeloid lineage priming, including CEBPB and ETS2, showed stage-associated higher regulon activity in severe than milder FA groups, though still remained below healthy control, a pattern consistent with a myeloid-skewed transcriptional state (**Figure 6a**). A similar pattern was observed for transcription factors associated with lymphoid priming, such as ETS1 and SOX5, which were modestly higher in severe FA than in milder groups but remained below healthy levels, consistent with reduced representation of lymphoid cells in PB (**Figure 6b**). In contrast, key metabolic and stress-response transcription factors, including NRF1, NFE2L2 (NRF2), ATF4, and FOXO3, showed a stage-associated reduction in activity across FA stages, suggesting reduced activity of transcriptional programs that maintain metabolic homeostasis under increasing genotoxic and inflammatory stress (**Figure 6c**). We also observed distinct activation patterns of inflammatory and cytokine-responsive regulators, including STAT1 and STAT3, which may reflect extrinsic cytokine signaling and chronic inflammatory exposure in the FA BM environment (**Figure 6d**). Finally, transcription factors associated with stem cell maintenance and lineage gatekeeping, including SPI1 and MEIS1, showed reduced regulon activity across FA groups, lowest in severe cytopenia (**Figure 6e**). This is consistent with reduced self-renewal potential and altered transcriptional programs that may contribute to impaired HSC identity in FA.

**Figure 6:**
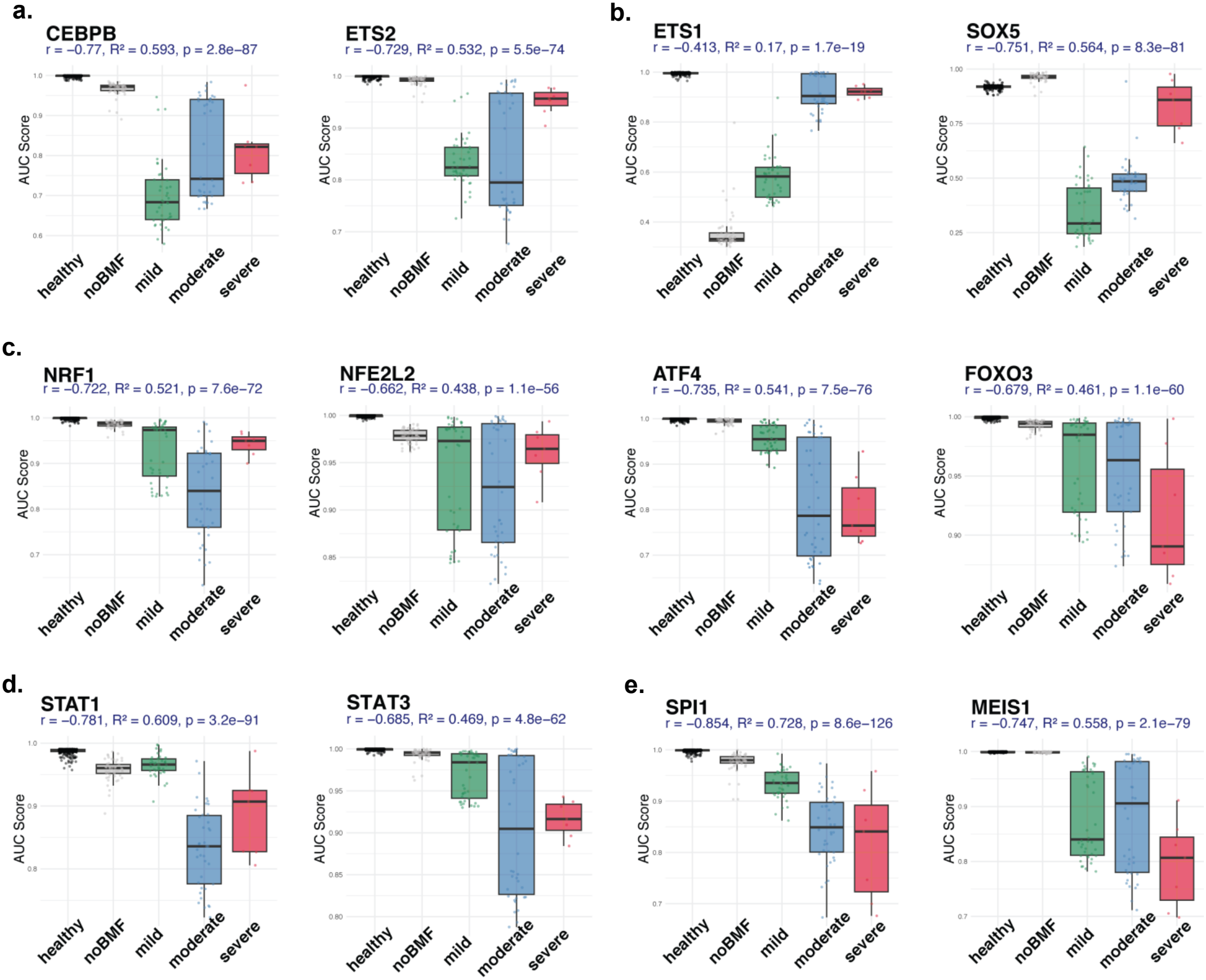
Coordinated shifts in transcription factor regulon activity in FA-A HSC/MPPs across disease severity stages. Transcription factor regulon activity in HSCs/MPPs from healthy controls and FANCA patients without (noBMF) or with mild, moderate, and severe cytopenia. **a.** Myeloid lineage-priming transcription factors. **b.** Lymphoid lineage-priming regulators. **c.** Metabolic and stress-response transcription factors. **d.** Inflammatory and cytokine-responsive regulators. **e.** Stem cell maintenance and lineage gatekeeping transcription factors. Data show regulon activity scores across patient groups representing distinct stages of BMF severity. A linear model was fit using an ordinal numeric encoding of severity. The plot subtitle reports Pearson r, model R², and the p-value for the slope term testing whether regulon activity changes linearly with severity. Box plots show the median (center line), interquartile range (box) and the most extreme value within 1.5 x IQR (whiskers); dots are individual cells. P-values shown are unadjusted. All regulons shown remained significant after Bonferroni correction at the cell level.

We next used CellChat^25^ to infer crosstalk between cells, including mesenchymal stromal cells (MSCs) in the BM microenvironment (**Figure 7a**), which may contribute to hematopoietic dysfunction. Ligand-receptor communication networks toward HSC/MPPs predicted fewer interactions in FA than in healthy controls, with the lowest in the moderate group (**Figure S12a**). Because interaction inference depends on transcript detection, which is sensitive to cell number (**Figure S3**), these analyses should be interpreted as exploratory. Differential analysis by cell type showed higher communication among immune populations and HSPCs, but fewer interactions between HSPCs and MSCs across FA severity (**Figure S12b-d**). At the pathway level, supportive routes (KIT, FLT3, ANGPT, PDGF) showed reduced signal, while inflammatory (IL-4, complement), mobilizing (PLAUR, CCL), and differentiation-driving signals (EPO, WNT, NOTCH) increased. These changes were detectable in FA with mild cytopenia, consistent with a remodeling of the signaling landscape (**Figure 7b-d**). As MSCs provide supportive signals to HSPCs and have been shown to be dysregulated in FA^49–53^, we performed an exploratory scRNA-seq analysis of MSCs from healthy controls and FA patients across cytopenia stages (mild, moderate and severe). Differential gene expression analysis comparing FA cytopenia patients to healthy controls revealed significant downregulation of key transcriptional regulators and signaling molecules, including FOSB, CEBPD, MYC, CXCL2, CCL, JUNB, and CEBPB (**Figure S13a**). GSEA demonstrated coordinated downregulation of critical microenvironmental pathways in FA MSCs, including TNF signaling, IL17 signaling, osteoclast differentiation, and cytokine-cytokine receptor interaction (**Figure S13b**). Unique differentially expressed gene signatures were also observed across FA patients (**Figure S14a-c**). CellChat analysis of MSC-HSC/MPPs communication revealed stage-specific ligand-receptor alterations. In FA with mild cytopenia, THY1 upregulation enhanced predicted interactions with ADGRE2/5, while CD99 and TNC downregulation weakened ITGA9-ITGB1 contacts. In FA-moderate, LAMB1 increased, strengthening adhesion to CD44, ITGA9-ITGB1, and ADGRE5, whereas LAMC1, HLA-C, COL6A2, and TNC declined, reducing adhesion and immune-related contacts. In FA severe, COL4A1 rose, expanding adhesive signaling to CD44, integrins, and ADGRE receptors, while many supportive ligands (TNC, COL6A1, IGFBP3, LAMC1, HLA-C, MDK, COL1A2, CXCL12) declined, weakening pathways such as CXCL12-CXCR4 and TNC-integrin (**Figure S15a-b**). Together, these results are consistent with stage-associated loss of MSC-derived supportive signaling and the emergence of dysregulated interactions in FA, as illustrated in our proposed model (**Figure 7e**), although these patterns warrant functional validation in future studies.

**Figure 7:**
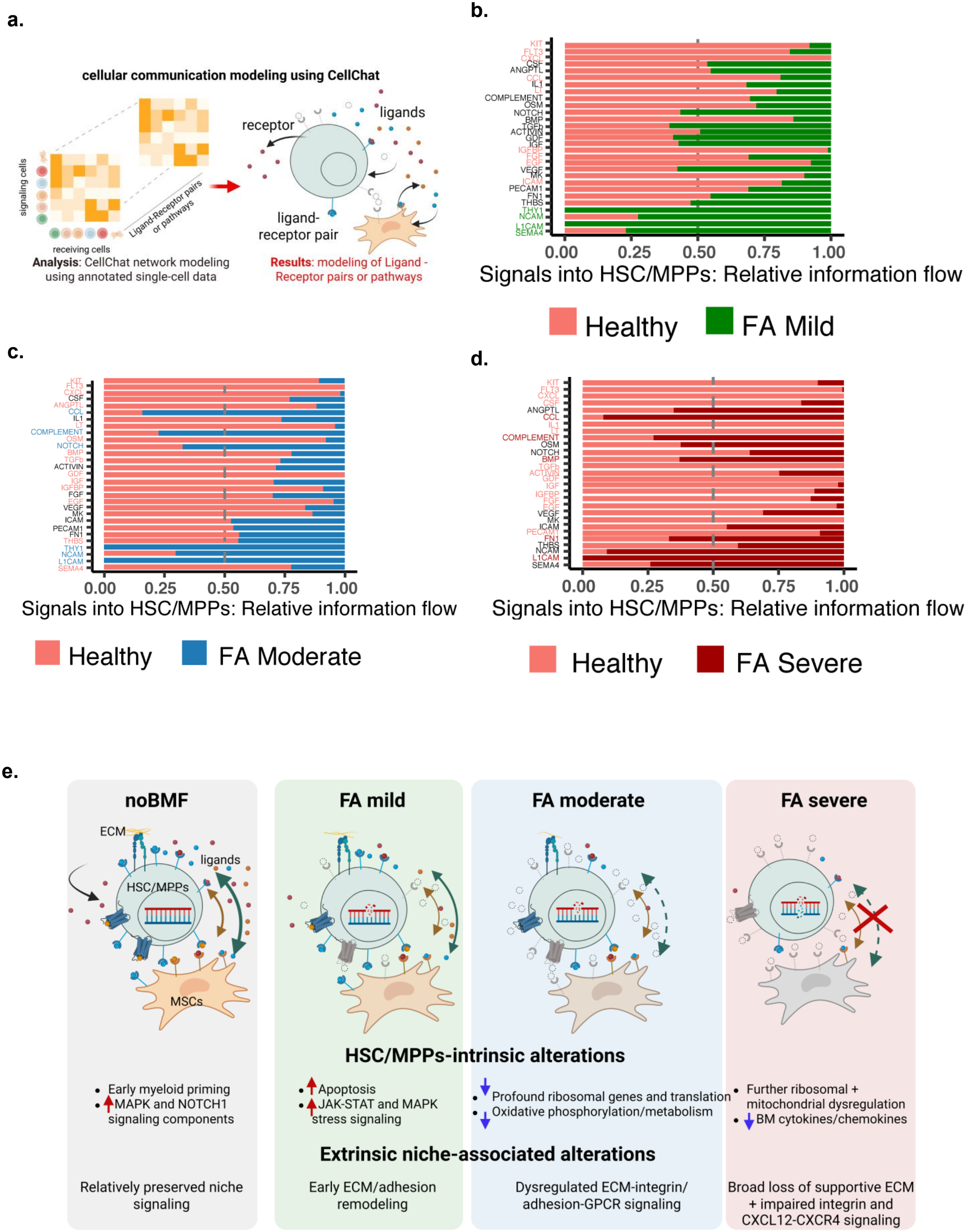
Stage-associated alterations in intrinsic and extrinsic signaling to HSC/MPPs in the FA-A BM niche. **a.** Schematic overview of the CellChat analysis workflow used to infer ligand-receptor signaling from our BM lineage and stromal enriched subsets into HSC/MPPs across FANCA disease stages. Schema modified from CellChat. Bar plot showing relative information flow (CellChat) for signaling pathways from BM lineage and stromal enriched subsets into HSC/MPPs in **b.** FA-mild, **c.** FA-moderate, and **d.** FA-severe FANCA patients versus pooled healthy controls. Pathways were selected for their relevance to hematopoiesis and ordered consistently across panels from canonical HSC-regulatory signaling, through inflammatory/stress and fate/developmental signals, to growth-factor programs and adhesion/niche/ECM interactions. For each pathway, bar length reflects the proportional contribution of each condition to that pathway’s total signaling activity (normalized to sum to 1). A paired Wilcoxon test determined significance per pathway: green/blue/red = significantly enriched in FA-mild/moderate/severe, respectively; orange = significantly enriched in healthy controls; black = not significant. HSC/MPPs and MSC numbers recovered from these samples were limited (Figure S3), so the following analyses should be interpreted as hypothesis-generating. **e.** Proposed model summarizing intrinsic (cell-autonomous, HSC/MPP-derived) and extrinsic (niche/microenvironment-derived) signaling changes across FA disease stages. Simplified schematic of BM communication between HSC/MPPs-MSCs not including other non-hematopoietic cells, immune, HSPCs, and other cells with roles in the BM niche. Signals from other cell types represented by the single arrow; dual arrows show HSC/MPPs-MSCs communication. Proposed model derived from clinical, CFC assays, proteomics, transcriptomics, and computed ligand-receptor pairs.

## Discussion

DNA repair is essential for genomic health and failure can lead to human disease. This is striking in the inherited DNA-repair deficiency FA, which results in severe BMF and cancer predisposition. However, the pathophysiology behind these processes remains poorly understood, which limits the ability to predict clinical course or implement stage-specific interventions. Here we define dysregulation in FA BM across stages of cytopenia severity, identifying alterations in stress response, translation machinery, metabolism, and signaling pathways including EGFR, alongside concurrent changes in the BM microenvironment (**Figure 7e**).

In FA patients with noBMF, we observed no significant differences in total clonogenic capacity by CFC assay or in ANC, Hgb, and platelet counts compared to healthy individuals. Yet this stage showed an increasing percentage of myeloid colonies by CFC and early changes in myeloid-priming gene expression profiles by scRNA-seq (**Figure 3c**, **3e**). Consistent with these early lineage changes, MAPK pathway gene expression was increased in noBMF HSC/MPPs by signature score and across noBMF HSPCs by Reactome enrichment (**Figure S4**). Several other signatures also differed at this stage (apoptosis regulators, NOTCH1, MYC-associated regulators, and G0/quiescence, **Figure 5a-f**), and while we cannot yet resolve how these relate to one another, the MYC-high state is the one with the clearest precedent in FA.

Prior single-cell profiling of FA patient HSPCs described coexisting high-MYC and high-TP53 subpopulations within FA BM, with MYC levels inversely correlated with aplastic status^8^. Consistent with this, MYC target genes were downregulated in HSC/MPPs from FA patients with cytopenia (**Figure 4b**), even though MYC-associated regulators were elevated above healthy donors at every stage (**Figure 5e**). The noBMF showed lower expression of apoptosis regulators (**Figure 5a**) whereas p53-dependent G1 DNA damage response scores did not differ significantly from healthy controls (**Figure 5e**). With mild and moderate BMF, apoptosis scores in HSC/MPPs rose significantly above healthy controls, while the p53-dependent G1 DNA damage scores were reduced.

This p53 pattern likely reflects the broader decrease in biosynthetic and proteostasis programs (**Figure 4b**, **5a**) rather than reduced p53 activity and does not contradict the exacerbated p53/p21 DNA damage response^5^. MYC-high and TP53-high HSPCs were previously described as separate populations, in which genes upregulated in one are downregulated in the other. A subset compartment containing proportionally fewer TP53-high cells would yield a low aggregate p53 signature. One way such a skew could arise is that scRNA-seq necessarily profiles surviving cells, since dying cells are lost during dissociation and quality filtering. HSC/MPPs with the highest p53 activation are those most likely to undergo apoptosis and would therefore be depleted from the sampled population. Under this model, the elevated apoptosis regulators at mild and moderate BMF may reflect ongoing loss of HSC/MPPs through p53-dependent or p53-independent routes. The lower BM plasma trophic factor levels we observe in BMF groups, including HGF, FGF2, AREG, and EGF, may deprive HSC/MPPs of critical survival signals from the BM niche. In severe BMF, apoptosis scores remained elevated relative to healthy controls with wider variability across cells, consistent with the clonal heterogeneity characteristic of advanced FA disease. Distinguishing these possibilities will require future validation, including protein-level assessment of p53 stabilization within defined HSC/MPP subpopulations, ideally paired with markers of replication stress and DNA damage. Elevated TGF-beta signaling contributes to BMF in FA, as shown in human FA fibroblasts and patient HSPCs^54^, although TGF-beta is neither overproduced by FA marrow stromal cells^55^ nor significantly elevated in PB relative to healthy^56^. We measured plasma ligand abundance rather than pathway activity, so the progressive reduction in TGFB1 we observe (**Figure 2e**) does not imply reduced TGF-beta signaling in HSPCs. Moreover, FANCA and FANCI function in nucleolar homeostasis and ribosome biogenesis in cell line models^57,58^, but their relationship to BMF progression remains unclear. In FANCA HSC/MPPs, we found reduced translational and metabolic signatures in BMF stages with cytopenia that were not present at the noBMF stage.

Among the ligand systems examined, EGFR-associated signaling showed the most consistent reduction across BMF groups and across modalities. We observed a reduction in EGFR ligand, pathway, and receptor-proxy abundance in FA BM in patients with more severe BMF, detected by transcriptomic, targeted proteomic, and single-analyte immunoassay platforms (**Figure 2e**, **Figure 5c, Figure S11**). This reduction coexists with the increased MAPK pathway gene expression described above. Since EGFR canonically signals through MAPK, the elevated MAPK score is unlikely to be driven by EGFR and more likely reflects input from other upstream receptors or stress-activated signals. Though mechanistic validation of a role for EGFR suppression in FA BMF remains to be established, the importance of EGF-EGFR signaling in hematopoiesis is well supported. EGF regulates hematopoietic regeneration after radiation injury^40^, augments self-renewal in aged HSCs^41^, and acts synergistically with G-CSF in regeneration^59^, with EGFR-dependent DNA repair through Akt and DNA-PKcs promoting murine and human hematopoietic regeneration^42^.

Notably, EGFR-dependent repair in HSPCs proceeds preferentially through non-homologous end joining^42^. This is of particular interest in FA, where disruption of the FA core complex skews double-strand break repair toward hyperactive, error-prone end joining^42,59^. Importantly, EGF and AREG both signal through EGFR but engage different downstream effectors with opposing consequences for the stem cell pool. Whereas EGF promotes DNA-PKcs-dependent repair and hematopoietic recovery^42^, niche-derived AREG acts on HSPCs through PI3K/AKT/mTOR to promote HSPC cycling at the expense of quiescence, and its blockade improves HSC function^39^. AREG elevation was damage-inducible, arising in LepR+ stromal cells of Fancd2^-/-^, Atm^-/-^, and aged mice following irradiation^39^, and is therefore not directly comparable to the steady-state ligand abundance we measured in unperturbed human BM. These observations suggest that AREG functions as a stress- and damage-induced EGFR ligand, mobilizing HSCs when the niche sustains genotoxic injury, while the reduced baseline AREG and EGF we observe reflect a loss of tonic EGFR ligand availability in BM. These findings suggest context-dependent mechanisms of EGFR signaling rather than conflicting results, and they indicate that identity of secreting cells, ligand, downstream effector pathway, stress context, and dose determine the consequences of signaling through this axis.

Since EGFR ligands can also act directly on MSCs^5,51–53^, this suggests the possibility of reciprocal signaling between HSPCs and the niche. Several downregulated differentially abundant proteins identified in our BM proteomics can be secreted by MSCs (**Figure 2**). Transcriptionally, FA MSCs showed reduced immediate-early and stress-responsive regulators and downregulation of cytokine signaling programs, with loss of supportive ligands in severe BMF groups and weakening of predicted CXCL12-CXCR4 and TNC-integrin signaling by CellChat analysis. We highlight that sample numbers were particularly limited for MSCs (**Figure S3**), and these findings should be regarded as hypothesis-generating and require confirmation in larger numbers. Whether niche defects are primary or secondary to BMF cannot be resolved in this study, though prior work establishes that the FA niche can impair hematopoiesis^13,35,39,49^, and that in a related syndrome niche-restricted *Sbds* loss impairs engraftment^52^ and may promote malignancy^60^. The BM microenvironment extends beyond MSCs, including endothelial, perivascular, osteolineage, and macrophage compartments that were not recovered in our assays and remain important to characterize in FA^4,61^.

HSPCs from FA patients with cytopenia also showed reduced translational and metabolic signatures, which were not altered in the noBMF group. Taken together, these data suggest a model in which intrinsic HSPC and extrinsic microenvironmental alterations involving MSCs (**Figure 7e**), other BM niche support, and immune cells^62^, co-occur across FA severity groups. Whether either compartment represents a viable point of intervention will require establishing causality. The molecular alterations we detect in noBMF patients are present in the absence of overt cytopenia, with potential relevance to gene therapy and gene editing, where adequate HSC yield is critical. Stabilizing metabolic and stress-response programs during this period of molecular perturbation may improve HSC fitness during *ex vivo* manipulation, an opportunity for future exploration. Several of the identified candidate pathways can also be pharmacologically modulated, including OSM, NRF2, and EGFR, and additional experiments could validate their role in FA.

Several limitations should be considered when interpreting these findings, and these define directions for future study. As different patients contribute to each severity group, our findings represent associations with BMF severity rather than within-patient progression, which would require longitudinal sampling to establish. The predominance of FANCA limits genotype-specific conclusions, and complementation group is associated with distinct clinical hematologic outcomes^63,64^. Allelic heterogeneity within FANCA is also a potential variable not accounted for here. Individuals with two predicted null alleles decline faster than those retaining at least one hypomorphic allele^65^, so patients in the same stratum may differ in residual FA pathway function. Finally, our study is hypothesis-generating and does not demonstrate causality. Larger longitudinal, multi-genotype cohorts with functional studies will be required to define which signatures are applicable to patients and targetable.

## Data availability

Source data and methods for patient samples and data are provided with this manuscript. Transcriptomic data are deposited in GEO under accession GSE314767.

## Acknowledgements

We thank the FA patient community, trial participants and families, Rhonda Perriman, and the Stanford Hematology team (Bert Glader, Jennifer Duda, Judith Lea, Kirsten Mouradian, Nancy Tang, Molly McGuinness), Stanford Clinical Trial Program (Nivedita Kunte, Alicia B. Olsen, Noor Ul-Huda Akhter, Upinder Kaur Gill, Hena Naz Din, Kirstin Dougall), Stanford Clinical Pathology laboratory (including Jean Oak, Dana Bangs, Jessie Williams), and the Stanford Center for Definitive and Curative Medicine. We acknowledge the Stanford Genomics Sequencing Core (S10OD025212, 1S10OD021763) especially Jason Wu, Krishna Sonpal, Dhananjay Wagh, and John Coller, and the Stanford University Human Immune Monitoring Center especially Tran Nguyen. The researchers acknowledge the Bass Center Tissue Biorepository at Stanford for providing the tissue samples used in this study (Min Huang, Kathy Sakamoto and Norman Lacayo). We thank Cindy Klein and Mark Krampf for lab management. We thank Prof. Jeffrey Bednarski (Washington University in St Louis), Alfredo de Jesús Rodríguez Gómez (Universidad Nacional Autónoma de México), and Prof. Asiri Ediriwickrema (Stanford University) for their insightful review of the manuscript.

## Authorship Contributions

C.S. conceptualized studies, performed experiments, data curation, formal analysis, computational analysis, and writing-original draft. Y.Y.C., S.S., and H.W. performed experiments and analyzed data. E.K., R.N., and M.S. provided primary sample collection support. R.P., M.G.R., K.W., M.P., A.B., R.A., and A.C. contributed to protocol initiation and constructive input. A.C. conceptualized studies, provided resources, funding acquisition, writing, and supervision. C.S., Y.Y.C., R.P., R.A., M.P., and A.C. edited the manuscript. All authors reviewed the manuscript and had final responsibility for the decision to submit the manuscript for publication.

