## Supplemental Figures and Tables for "Stage-Specific Hematopoietic Metabolic and Niche Signaling Alterations in Fanconi Anemia from Early Disease to Bone Marrow Failure"

**Supplemental Table 1: Clinical and hematologic characteristics of healthy pediatric controls and FA patients stratified by cytopenia severity.** The table summarizes the number of patients, age, FA genotype, gender distribution, and peripheral blood parameters including white blood cell count (WBC), absolute neutrophil count (ANC), platelet count, and hemoglobin. Displays blood counts from FA patients carrying distinct FANC mutations and grouped by cytopenia levels as previously reported. Genotypes are pooled based on cytopenia. Values are presented as mean, range, and P-values compared to healthy where available. [#]Blood count data were unavailable for four of the healthy control samples. *$P < 0.05$, **$P < 0.05$, ***$P < 0.005$.

| **Healthy and FA patients** | | | | | | |
| --- | --- | --- | --- | --- | --- | --- |
| | **Healthy controls** | **FA w/o cytopenia** | **FA mild cytopenia** | **FA moderate cytopenia** | **FA severe cytopenia** | **FA mosaics** |
| **Number of individuals** | 3-7[#] | 4 | 3 | 7 | 6 | 3 |
| **Mean age (y/o)<br>range** | 10<br>9 - 12 y/o | 3<br>2 - 4 y/o | 3<br>2 - 6 y/o | 11<br>6 - 16 y/o | 10<br>6 - 24 y/o | 9<br>4 - 19 y/o |
| **Gender** | 2 females, 1 male | 2 females, 2 males | 1 female, 2 males | 6 females, 1 male | 3 females, 3 males | 2 females, 1 male |
| **FA Genotype** | | FANCA (n=2);<br>BRCA2 (n=2) | FANCA (n=3) | FANCA (n=5);<br>FANCC (n=1);<br>FANCF (n=1) | FANCA (n=4);<br>FANCG (n=1);<br>FANCI (n=1) | FANCA (n=2);<br>FANCD2 (n=1) |
| **Blood Count:** Mean ± SEM (range) P-value | | | | | | |
| **WBC (k/uL)** | 8.17 ± 2.12 (6.7-10.6) | 12.15 ± 1.49 (8.70 -15.80)<br>P = 0.11 | 8.10 ± 1.80 (6.10-11.70)<br>P = 0.98 | 4.03 ± 0.37 (2.60-5.50)<br>**P = 0.002 | 2.43 ± 0.44 (0.9-3.80)<br>**P = 0.0008 | 4.43 ± 0.32 (4.4-5.0)<br>*P = 0.042 |
| **ANC (k/uL)** | 4.32 ± 1.42 (3.22-5.93) | 3.12 ± 0.24 (2.50-3.63)<br>P = 0.17 | 3.35 ± 1.22 (1.97-5.79)<br>P = 0.55 | 1.37 ± 0.13 (0.7-1.74)<br>**P = 0.001 | 0.36 ± 0.12 (0.02-0.79)<br>***P = 0.0002 | 1.37 ± 0.24 (0.92 - 1.72)<br>*P = 0.026 |
| **Platelets (k/uL)** | 368.67 ± 89.79 (299-470) | 320 ± 39.60 (240-406)<br>P = 0.48 | 120.33 ± 4.91 (114-130)<br>*P = 0.01 | 36.43 ± 3.12 (24-48)<br>***P < 0.0001 | 21.33 ± 4.63 (8-36)<br>***P < 0.0001 | 150.0 ± 22.72 (144-192)<br>*P = 0.018 |
| **Hemoglobin (g/dL)** | 12.87 ± 0.47 (12.5-13.4) | 13.53 ± 0.69 (14.50-12.60)<br>P = 0.47 | 12.03 ± 0.09 (11.90-12.20)<br>*P = 0.04 | 10.90 ± 0.56 (8.70-12.80)<br>*P = 0.0495 | 8.80 ± 0.43 (7.60-9.90)<br>***P = 0.0005 | 12.15 ± 0.25 (7.3-12.40)<br>P = 0.170 |

**Supplemental Table 2: Patient genotype and cytopenia classification.** Respective FANC gene mutations, the resulting amino acid changes, associated pathogenicity classifications, and the clinical severity of BMF for each FA patient. Frameshift, missense, nonsense, and splice site variants are noted where applicable. Not all patients had sufficient sample material for all assays. Patients marked with an asterisk (*) were included in single-cell RNA sequencing (scRNA-seq) analysis. VUS for variant of uncertain significance. One FANCG patient was sampled at two time points: one sample was collected when the patient had mild cytopenia, and another when the patient had severe cytopenia. The two samples were analyzed separately.

| Patients | FANC Mutation | Amino Acid Change | Pathogenicity | Severity of BMF |
|---|---|---|---|---|
| 1* | FANCA c.3913C>T | p.(Leu1305Phe) | VUS | noBMF |
| | FANCA c.3813dup | p.(His1272Thrfs*6). | Pathogenic | |
| 2* | FANCA c.(522+1_523-1)_(3066+1_3067-1)del | - | Pathogenic | noBMF |
| | FANCA c.(522+1_523-1)_(3066+1_3067-1)del | - | Pathogenic | |
| 3* | BRCA2 c.8377G>A | p. Gly2793Arg) | Pathogenic | noBMF |
| | BRCA2 c.9699_9702del | p.Cys3233Trpfs*15 | Pathogenic | |
| 4* | BRCA2 c.8377G>A | p. Gly2793Arg) | Pathogenic | noBMF |
| | BRCA2 c.9699_9702del | p.Cys3233Trpfs*15 | Pathogenic | |
| 5* | FANCA c.1827-1G>A is | - | Pathogenic | Mild |
| | FANCA c.189+1G>A | - | Pathogenic | |
| 6* | FANCA c.3558dup | p.(Arg1187Glufs*28) | Pathogenic | Mild |
| | FANCA c.3425G>T | p.(Cys1142Phe) | VUS | |
| 7* | FANCA c.2557C>T | p.(Arg853*) | Pathogenic | Mild |
| | FANCA c.2557C>T | p.(Arg853*) | Pathogenic | |
| 8* | FANCA c.4015del | p.(Leu1339Serfs*24) | Pathogenic | Mild - mosaic |
| | FANCA c.(596+1_597-1)_(893+1_894-1)del | - | Pathogenic | |
| 9 | FANCF c.2T>G (initiator codon) | p.(Met1Arg) | Pathogenic | Moderate |
| 10* | FANCA c.4116dup | p.(Thr1373Tyrfs*52) | Pathogenic | Moderate |
| | FANCA c.4116dup | p.(Thr1373Tyrfs*52) | Pathogenic | |
| 11* | FANCC c.67del, p.(Asp23Ilefs*23) | - | Pathogenic | Moderate |
| | FANCC c.1417C>T, p.(Gln473*) | - | Pathogenic | |
| 12* | FANCA c.1566+5G>C | - | VUS | Moderate |
| | FANCA c.(?_-1)_(2852+1_2853-1)del | - | Pathogenic | |
| 13 | FANCA (deletion exons 12-31) | - | Pathogenic | Moderate |
| | FANCA (deletion exons 9-10) | - | Pathogenic | |
| 14* | FANCA c.3348+1G>A (IVS33+1G>A) | splice donor | Pathogenic | Moderate |
| | FANCA c.3348+1G>A (IVS33+1G>A) | splice donor | Pathogenic | |
| 15 | FANCA c.4015del | p.(Leu1339Serfs*24) | Pathogenic | Moderate - mosaic |
| | FANCA c.(596+1_597-1)_(893+1_894-1)del | | Pathogenic | |
| 16* | FANCA c.3163C>T | p.(Arg1055Trp) | Pathogenic | Moderate |
| | FANCA c.3908T>C | p.(Leu1303Pro) | VUS | |
| 17 | FANCD2 c.3224+1G>T | splice donor | Likely Pathogenic | Severe - mosaic |
| | FANCD2 c.458T>C | p.Leu153Ser | VUS | |
| 18* | FANCA c.2222+1G>A | - | Pathogenic | Severe |
| | FANCA c.1A>C | p.(Met1?) | Pathogenic | |
| 19* | FANCG c.1795_1804del | p.(Trp599Profs*49) | Pathogenic | Severe |
| | FANCG c.313G>T | p.(Glu105*) | Pathogenic | |
| 20* | FANCA c.4261-2A>G | - | Pathogenic | Severe |
| | FANCA c.1433C>G | p.(Ser478*) | Pathogenic | |
| | FANCA c.1628C>T | p.(Pro543Leu) | VUS | |
| 21* | FANCI c.3622_3623del | p.Leu1208Valfs*11 | Pathogenic | Severe |
| | FANCI c.3604G>C | p.Gly1202Arg | Likely pathogenic | |
| 22* | FANCA c.3348+1G>A (IVS33+1G>A) | splice donor | Pathogenic | Severe |
| | FANCA c.3348+1G>A (IVS33+1G>A) | splice donor | Pathogenic | |
| 23* | FANCA c.3971C>T | p.(Pro1324Leu) | Pathogenic | Severe |
| | FANCA c.(2504+1_2505-1)_(3626+1_3627-1)del | - | Pathogenic | |

***included in scRNA-seq analysis**

**a.**

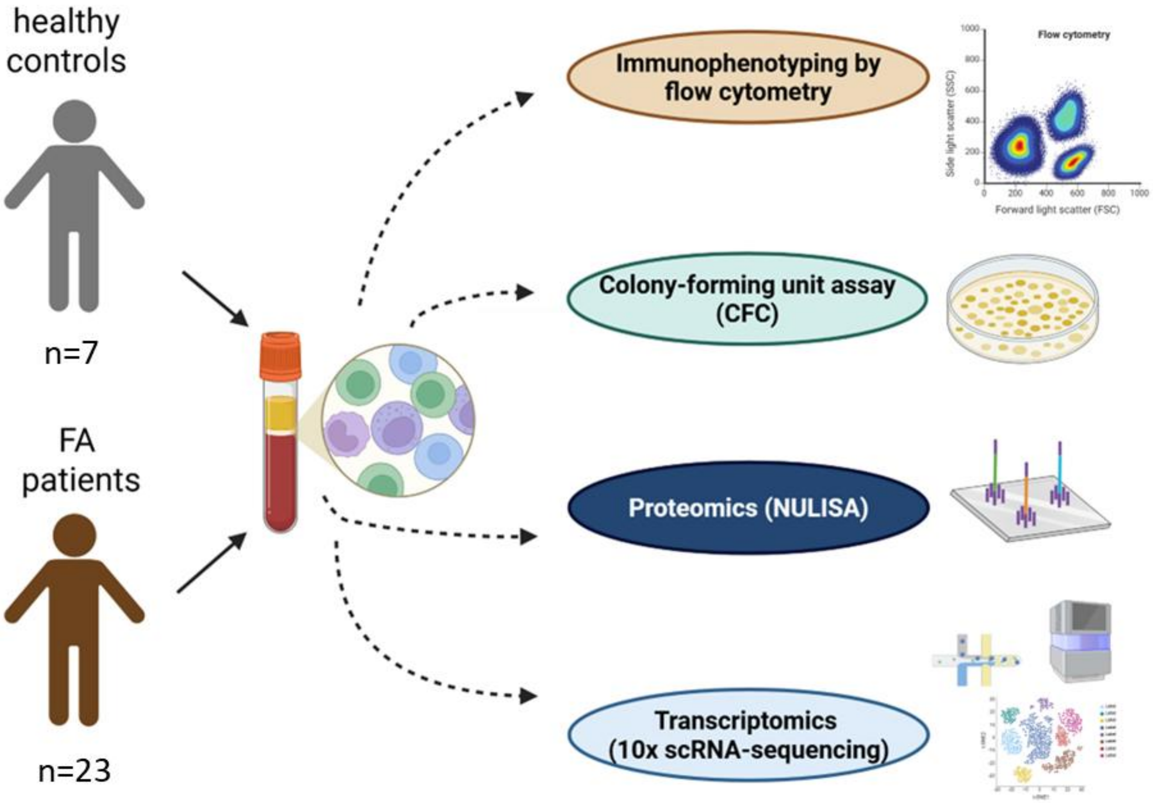


**b.**

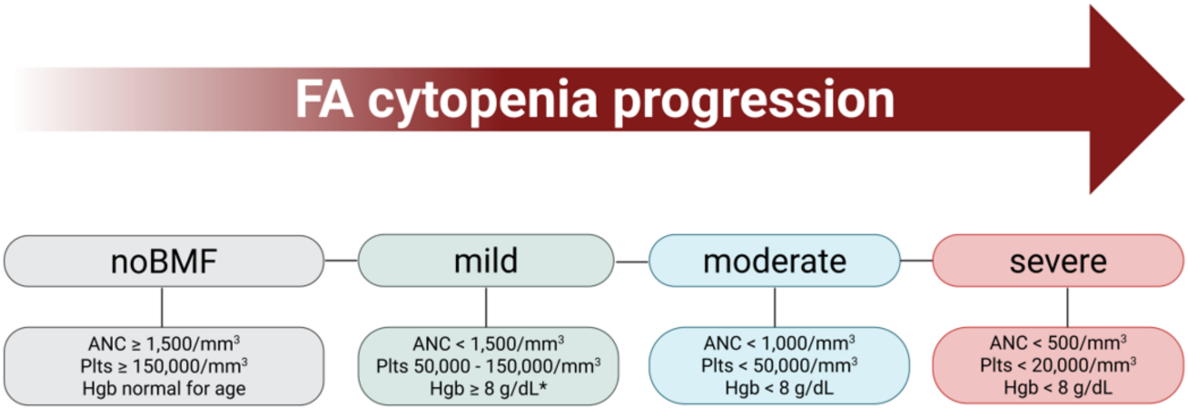


**Supplemental Figure 1: Experimental workflow and patient stratification. a.** BM samples were collected from 7 healthy pediatric controls and 23 patients with varying degrees of FA severity and genotypes, as described in Table 1, for the analyses listed in the diagram. **b.** The diagram illustrates classification of patients into four categories: noBMF (patients without cytopenia), mild, moderate, and severe, according to complete blood count thresholds for neutrophils, platelets, and hemoglobin, as previously described in the stratification of hematologic abnormalities[17]. *Less than normal for age but > 8 g/dL.

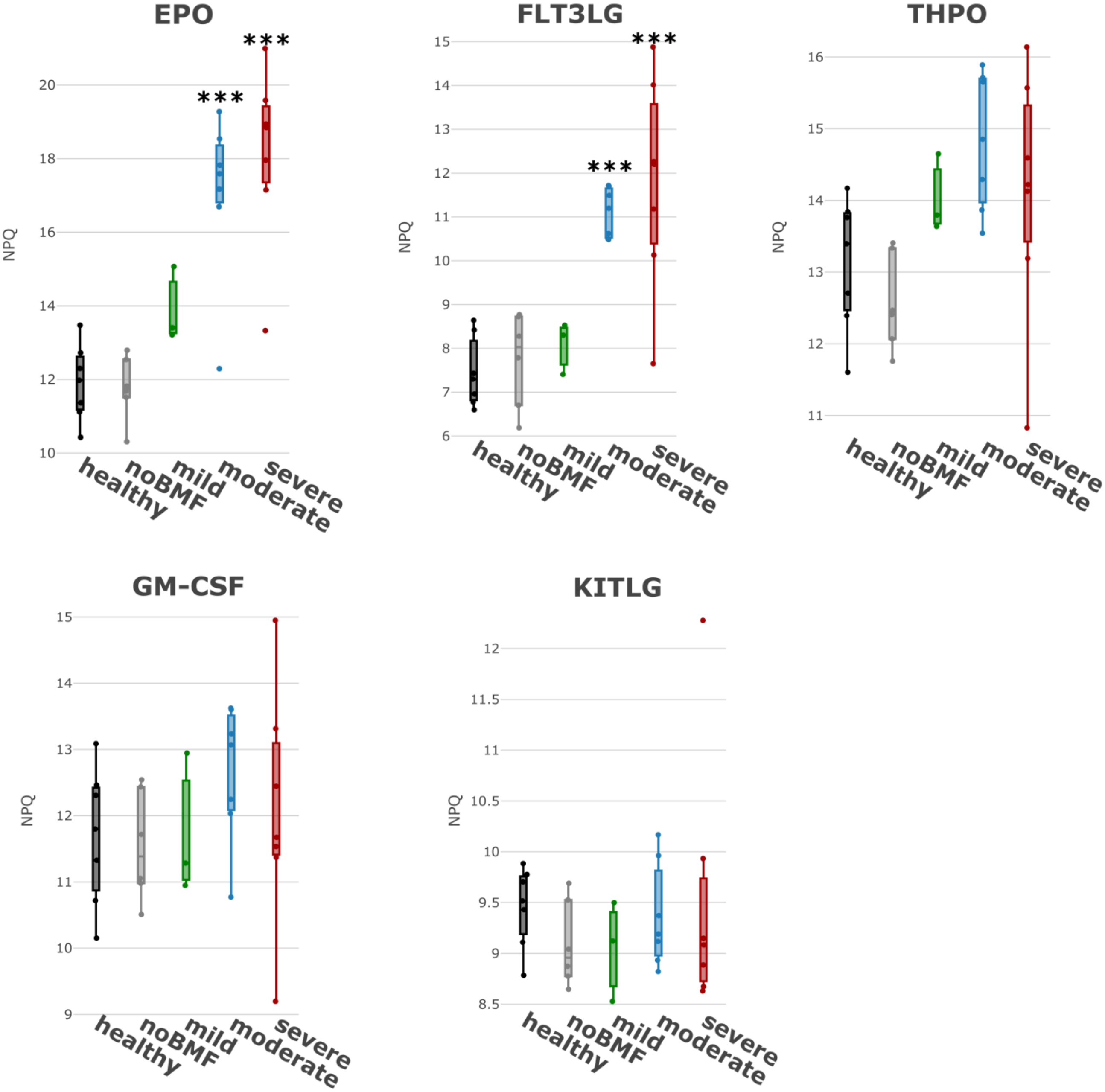


**Supplemental Figure 2: Soluble BM plasma proteins associated with hematopoiesis.** BM proteomics of selected cytokines from plasma, comparing FA groups (FA noBMF (n=6), FA mild (n=3), FA moderate (n=7), FA severe (n=7)) with healthy controls. Differentially expressed proteins were considered significant at $p < 0.05$ after Bonferroni correction for multiple testing *$P < 0.05$, **$P < 0.05$, ***$P < 0.005$. NPQ as normalized protein quantification.

**a.**

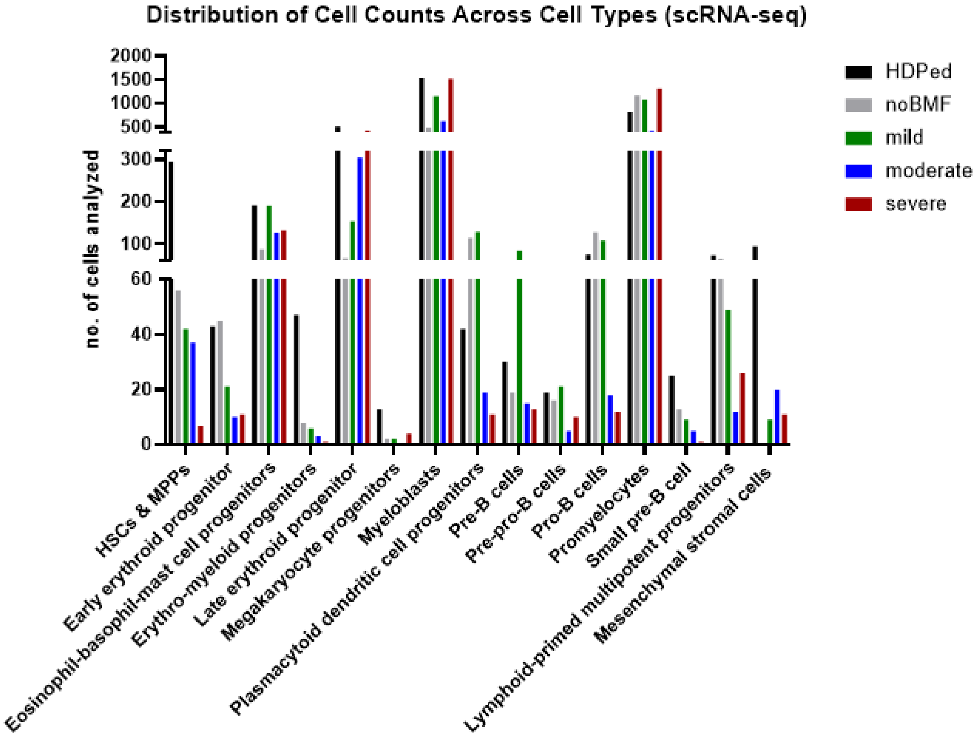


**b.**

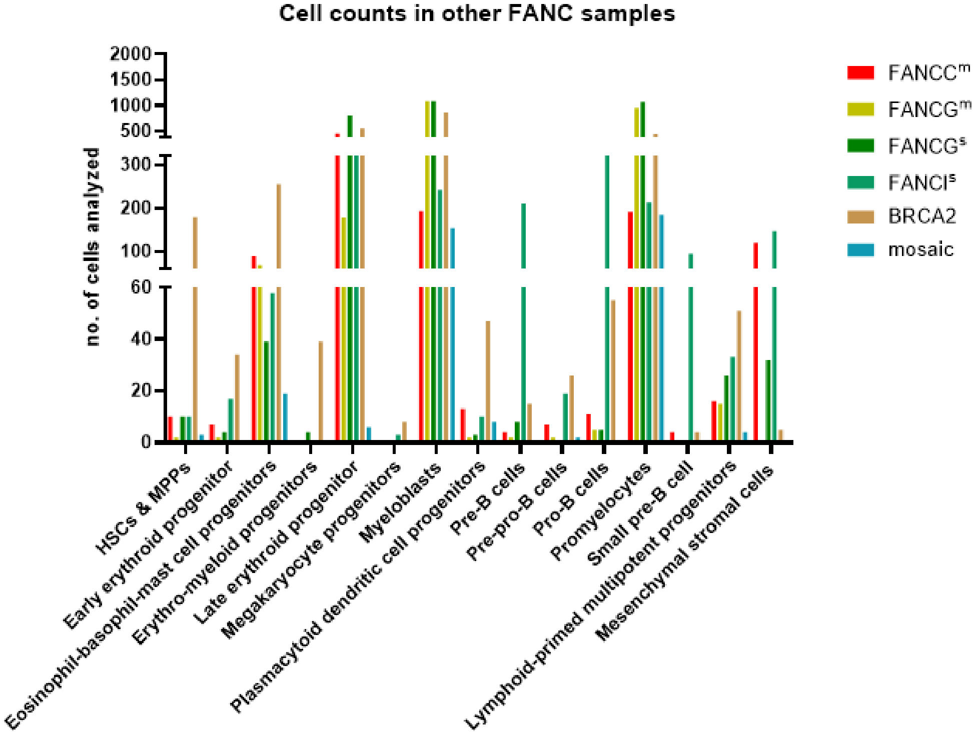


**Supplemental Figure 3: Distribution of cell counts across cell types identified by scRNA-seq. a.** Cell-type distribution in healthy controls (n=3) and individuals with FANCA variants, stratified by disease severity (FA noBMF (n=2), FA mild (n=3), FA moderate (n=4), FA severe (n=3)). **b.** Cell-type distribution across individuals with Fanconi anemia arising from other FANC phenotypes. $FANCC^m$ (n=1), $FANCG^m$ (n=1), $FANCG^s$ (n=1), $FANCI^s$ (n=1), FANCA mosaic (n=1) and BRCA2 (n=2). Superscript m=moderate, s=severe cytopenia. Mosaic patient had FANCA genotype with mild cytopenia. One FANCG patient was sampled at two time points: one sample was collected when the patient had mild cytopenia, and another when the patient had severe cytopenia. The two samples were analyzed separately.

**a.**

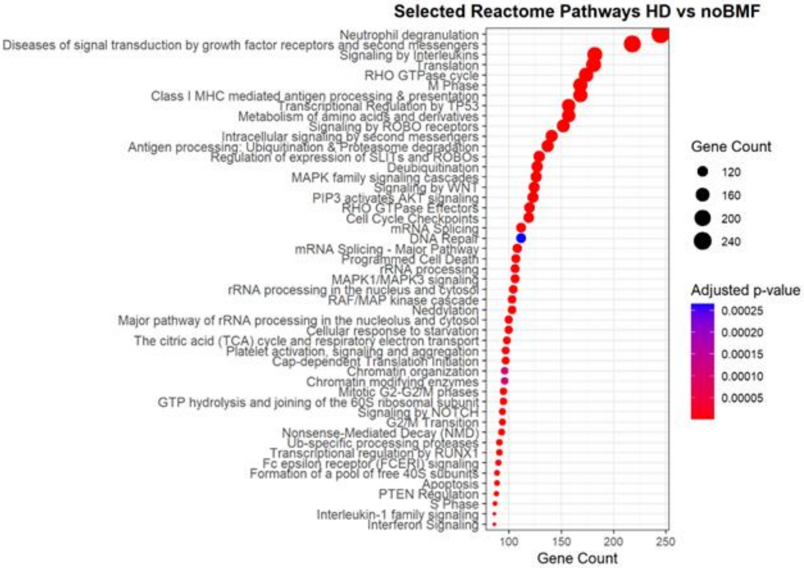



**b.**

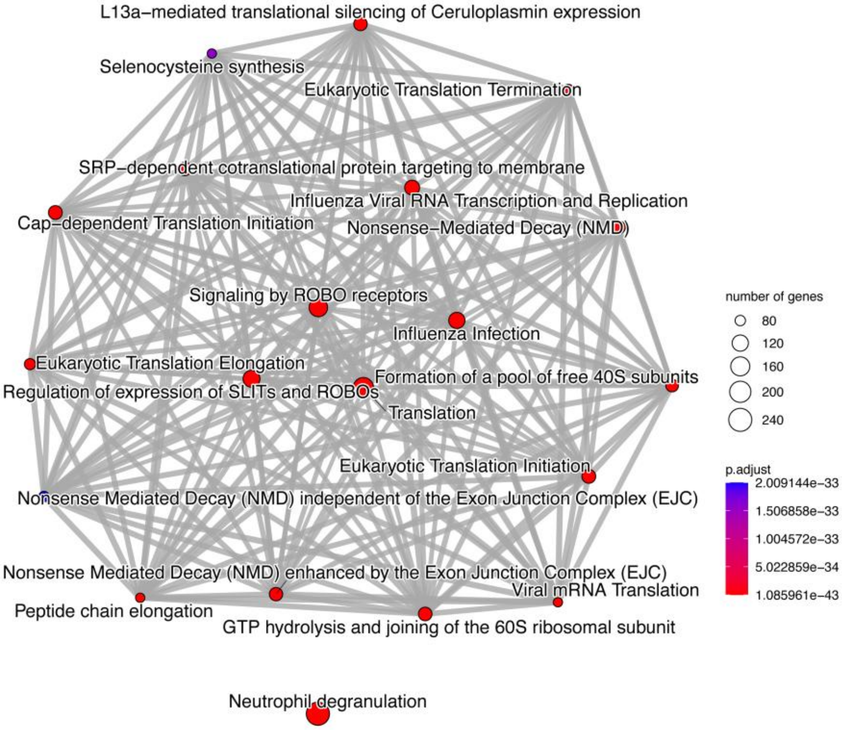



**Supplemental Figure 4: Translation machinery disruption observed in FA-A patients without cytopenia.** **a.** Reactome pathway enrichment analysis comparing gene expression profiles between FA patients without bone marrow failure (noBMF) and healthy controls. Bar graph displays significantly enriched biological pathways ranked by adjusted p-value. **b.** Network visualization of interconnected pathways from Reactome analysis comparing pre-symptomatic FA (noBMF) to healthy controls, with nodes representing individual biological pathways and edges indicating functional relationships. Node size and color intensity correspond to statistical significance of pathway enrichment. Analysis performed using Reactome database with multiple testing correction applied.

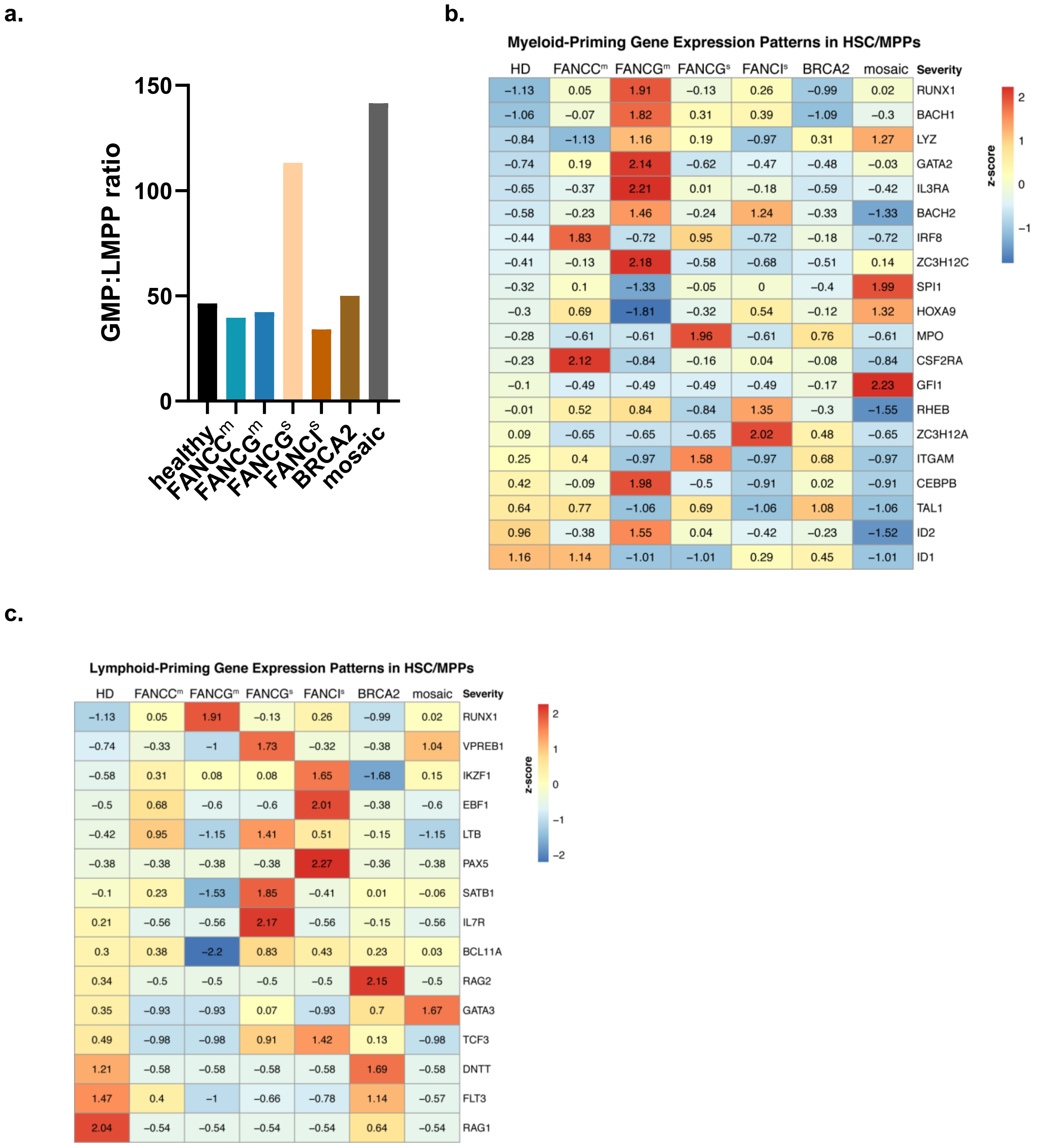



**b.**

**Myeloid-Priming Gene Expression Patterns in HSC/MPPs**

| HD | FANCC$^m$ | FANCG$^m$ | FANCG$^s$ | FANCI$^s$ | BRCA2 | mosaic | Severity |
|---|---|---|---|---|---|---|---|
| −1.13 | 0.05 | 1.91 | −0.13 | 0.26 | −0.99 | 0.02 | RUNX1 |
| −1.06 | −0.07 | 1.82 | 0.31 | 0.39 | −1.09 | −0.3 | BACH1 |
| −0.84 | −1.13 | 1.16 | 0.19 | −0.97 | 0.31 | 1.27 | LYZ |
| −0.74 | 0.19 | 2.14 | −0.62 | −0.47 | −0.48 | −0.03 | GATA2 |
| −0.65 | −0.37 | 2.21 | 0.01 | −0.18 | −0.59 | −0.42 | IL3RA |
| −0.58 | −0.23 | 1.46 | −0.24 | 1.24 | −0.33 | −1.33 | BACH2 |
| −0.44 | 1.83 | −0.72 | 0.95 | −0.72 | −0.18 | −0.72 | IRF8 |
| −0.41 | −0.13 | 2.18 | −0.58 | −0.68 | −0.51 | 0.14 | ZC3H12C |
| −0.32 | 0.1 | −1.33 | −0.05 | 0 | −0.4 | 1.99 | SPI1 |
| −0.3 | 0.69 | −1.81 | −0.32 | 0.54 | −0.12 | 1.32 | HOXA9 |
| −0.28 | −0.61 | −0.61 | 1.96 | −0.61 | 0.76 | −0.61 | MPO |
| −0.23 | 2.12 | −0.84 | −0.16 | 0.04 | −0.08 | −0.84 | CSF2RA |
| −0.1 | −0.49 | −0.49 | −0.49 | −0.49 | −0.17 | 2.23 | GFI1 |
| −0.01 | 0.52 | 0.84 | −0.84 | 1.35 | −0.3 | −1.55 | RHEB |
| 0.09 | −0.65 | −0.65 | −0.65 | 2.02 | 0.48 | −0.65 | ZC3H12A |
| 0.25 | 0.4 | −0.97 | 1.58 | −0.97 | 0.68 | −0.97 | ITGAM |
| 0.42 | −0.09 | 1.98 | −0.5 | −0.91 | 0.02 | −0.91 | CEBPB |
| 0.64 | 0.77 | −1.06 | 0.69 | −1.06 | 1.08 | −1.06 | TAL1 |
| 0.96 | −0.38 | 1.55 | 0.04 | −0.42 | −0.23 | −1.52 | ID2 |
| 1.16 | 1.14 | −1.01 | −1.01 | 0.29 | 0.45 | −1.01 | ID1 |



**c.**

**Lymphoid-Priming Gene Expression Patterns in HSC/MPPs**

| HD | FANCC$^m$ | FANCG$^m$ | FANCG$^s$ | FANCI$^s$ | BRCA2 | mosaic | Severity |
|---|---|---|---|---|---|---|---|
| −1.13 | 0.05 | 1.91 | −0.13 | 0.26 | −0.99 | 0.02 | RUNX1 |
| −0.74 | −0.33 | −1 | 1.73 | −0.32 | −0.38 | 1.04 | VPREB1 |
| −0.58 | 0.31 | 0.08 | 0.08 | 1.65 | −1.68 | 0.15 | IKZF1 |
| −0.5 | 0.68 | −0.6 | −0.6 | 2.01 | −0.38 | −0.6 | EBF1 |
| −0.42 | 0.95 | −1.15 | 1.41 | 0.51 | −0.15 | −1.15 | LTB |
| −0.38 | −0.38 | −0.38 | −0.38 | 2.27 | −0.36 | −0.38 | PAX5 |
| −0.1 | 0.23 | −1.53 | 1.85 | −0.41 | 0.01 | −0.06 | SATB1 |
| 0.21 | −0.56 | −0.56 | 2.17 | −0.56 | −0.15 | −0.56 | IL7R |
| 0.3 | 0.38 | −2.2 | 0.83 | 0.43 | 0.23 | 0.03 | BCL11A |
| 0.34 | −0.5 | −0.5 | −0.5 | −0.5 | 2.15 | −0.5 | RAG2 |
| 0.35 | −0.93 | −0.93 | 0.07 | −0.93 | 0.7 | 1.67 | GATA3 |
| 0.49 | −0.98 | −0.98 | 0.91 | 1.42 | 0.13 | −0.98 | TCF3 |
| 1.21 | −0.58 | −0.58 | −0.58 | −0.58 | 1.69 | −0.58 | DNTT |
| 1.47 | 0.4 | −1 | −0.66 | −0.78 | 1.14 | −0.57 | FLT3 |
| 2.04 | −0.54 | −0.54 | −0.54 | −0.54 | 0.64 | −0.54 | RAG1 |



**Supplemental Figure 5: Heatmap showing gene expression patterns associated with lineage priming**. **a.** Bar graph displaying GMP:LMPP progenitor ratios calculated from scRNA-seq cell counts FA genotypes. **b.** Heatmap showing expression of genes associated with myeloid commitment lineage-specific genes. **c.** Heatmap showing expression of genes associated with lymphoid commitment lineage-specific genes. (FA noBMF (n=6), FA mild (n=3), FA moderate (n=7), FA severe (n=7)). One FANCG patient was sampled at two time points: one sample was collected when the patient had mild cytopenia, and another when the patient had severe cytopenia. The two samples were analyzed separately. Healthy abbreviated as HD. Superscript m=moderate, s=severe cytopenia. Mosaic patient had FANCA genotype with mild cytopenia.

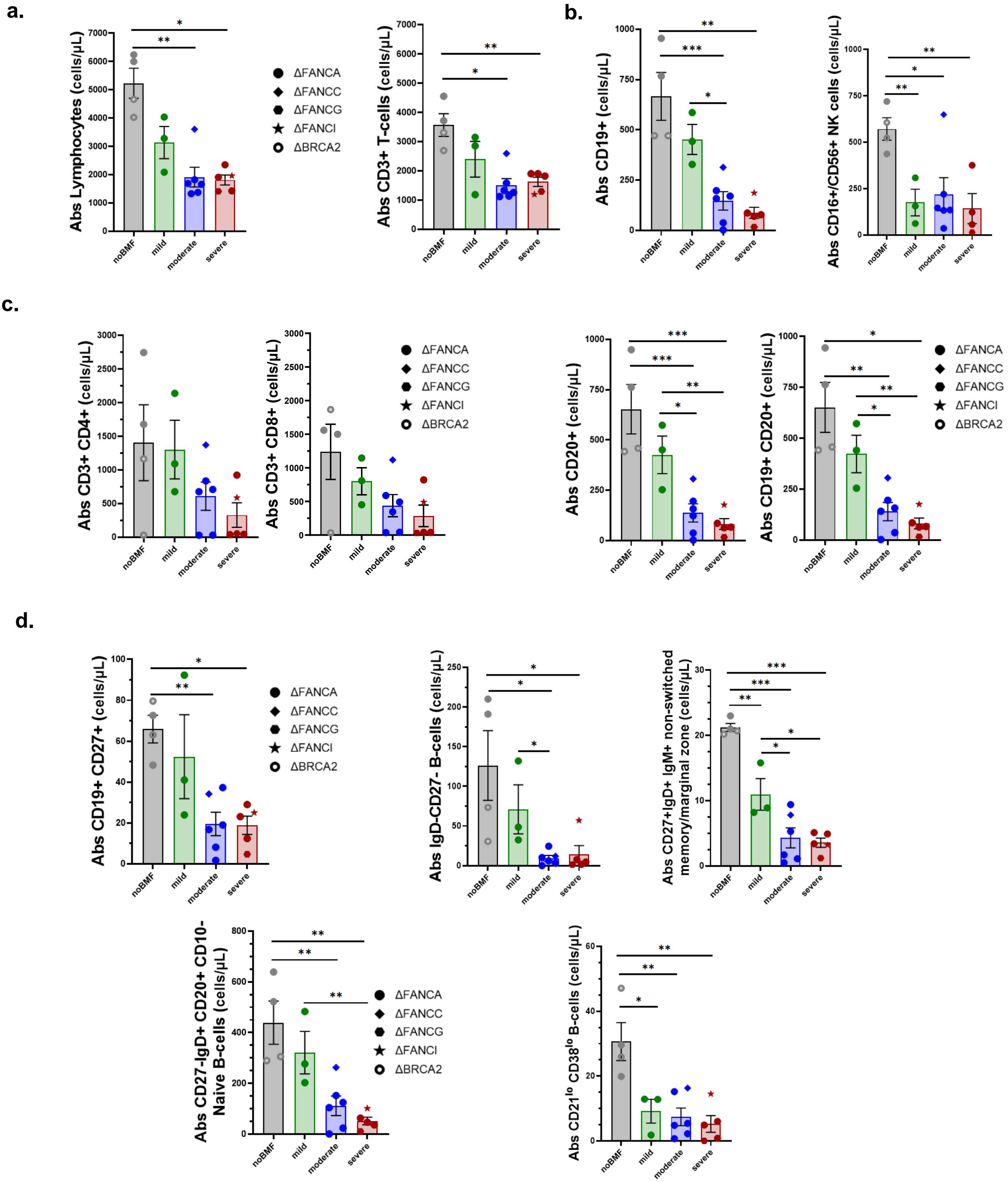


**Supplemental Figure 6: Declining immune subsets in FA patients with cytopenia severity.** Absolute cellular composition of **a.** lymphocytes, $CD3^+$ T cells, B cells and NK cells in the peripheral blood of FA patients. **b.** $CD4^+$ and $CD8^+$ subsets within $CD3^+$ T cells. **c.** $CD20^+$ B-cell subsets. **d.** Other B-cell subsets. Statistical significance: Data are presented as mean ± SEM, and statistical significance was assessed using unpaired Student’s t-tests.. *$P < 0.05$, **$P < 0.05$, ***$P < 0.005$.

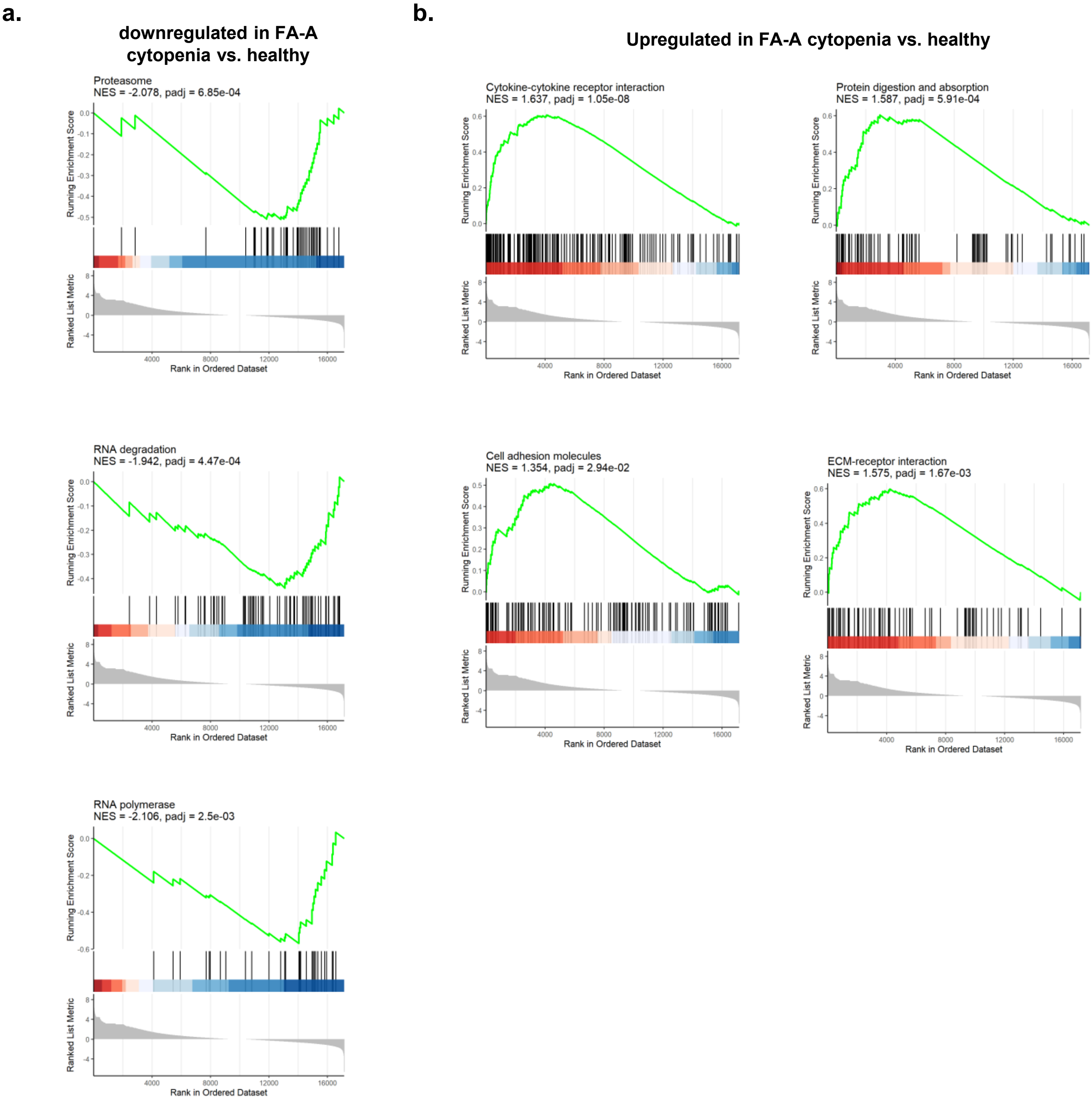


**Supplemental Figure 7: Pathway enrichment by GSEA in HSC/MPPs from FA patients with cytopenia vs. healthy controls. a.** Representative KEGG pathways with negative normalized enrichment scores (NES) in the FA-vs-healthy comparison. **b.** Representative KEGG pathways with positive NES in the same comparison. The green curve shows the running enrichment score (ES) as genes are traversed along the ranked list. Vertical tick marks indicate the positions of gene hits from the pathway. The colored bar depicts the ranked-list order/metric (as defined in Methods), and the bottom trace shows the ranked-list metric distribution. Panel headers report the normalized enrichment score (NES) and FDR-adjusted p value (p-adj) computed by GSEA. The sign of the NES reflects the direction of enrichment.

### Severity-Associated Gene Expression Programs

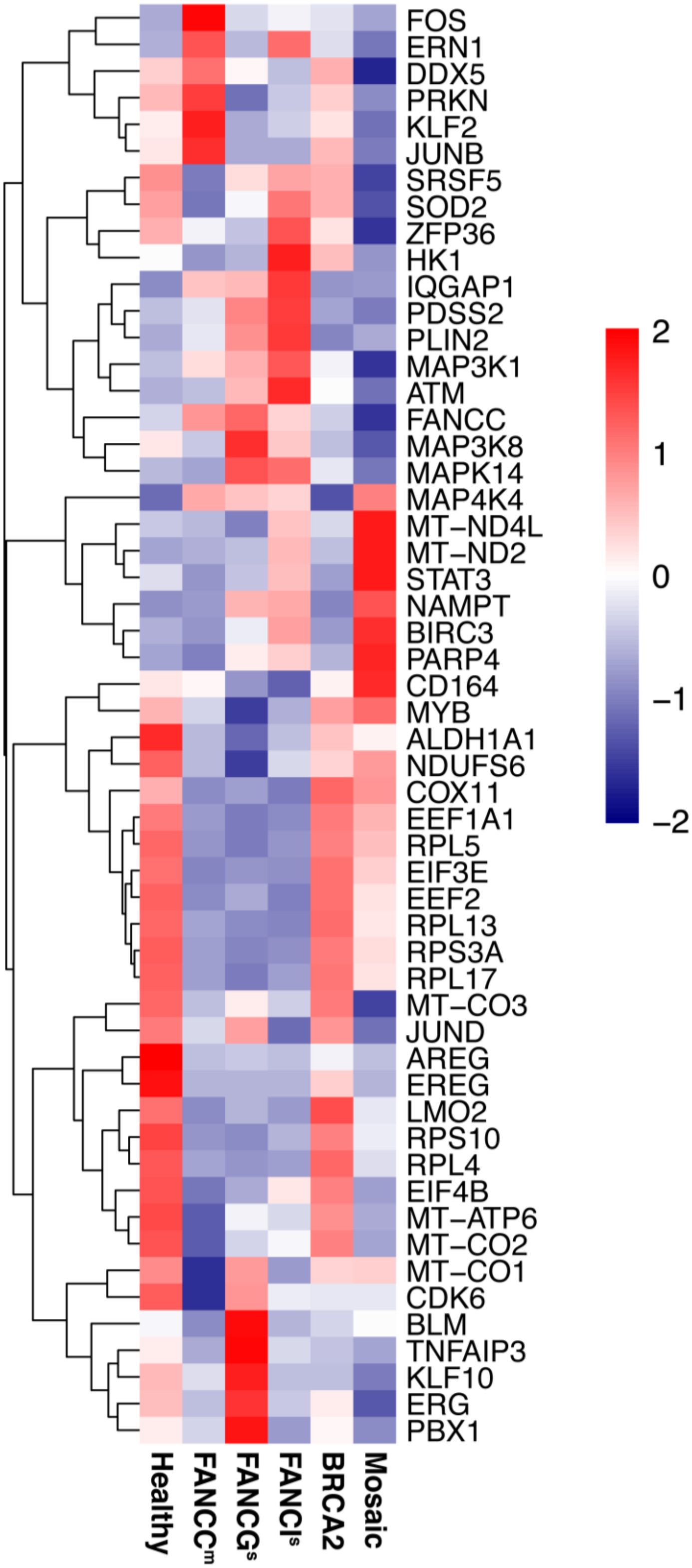


**Supplemental Figure 8: Distinct transcriptional patterns in FA patients with varying FANC mutations compared to healthy controls.** Heatmap showing expression patterns of genes differentially expressed in FANCA patients (by disease severity) visualized across all FA genotypes in the HSC/MPP subset. Superscript m=moderate, s=severe cytopenia. Mosaic patient had FANCA genotype with mild cytopenia.

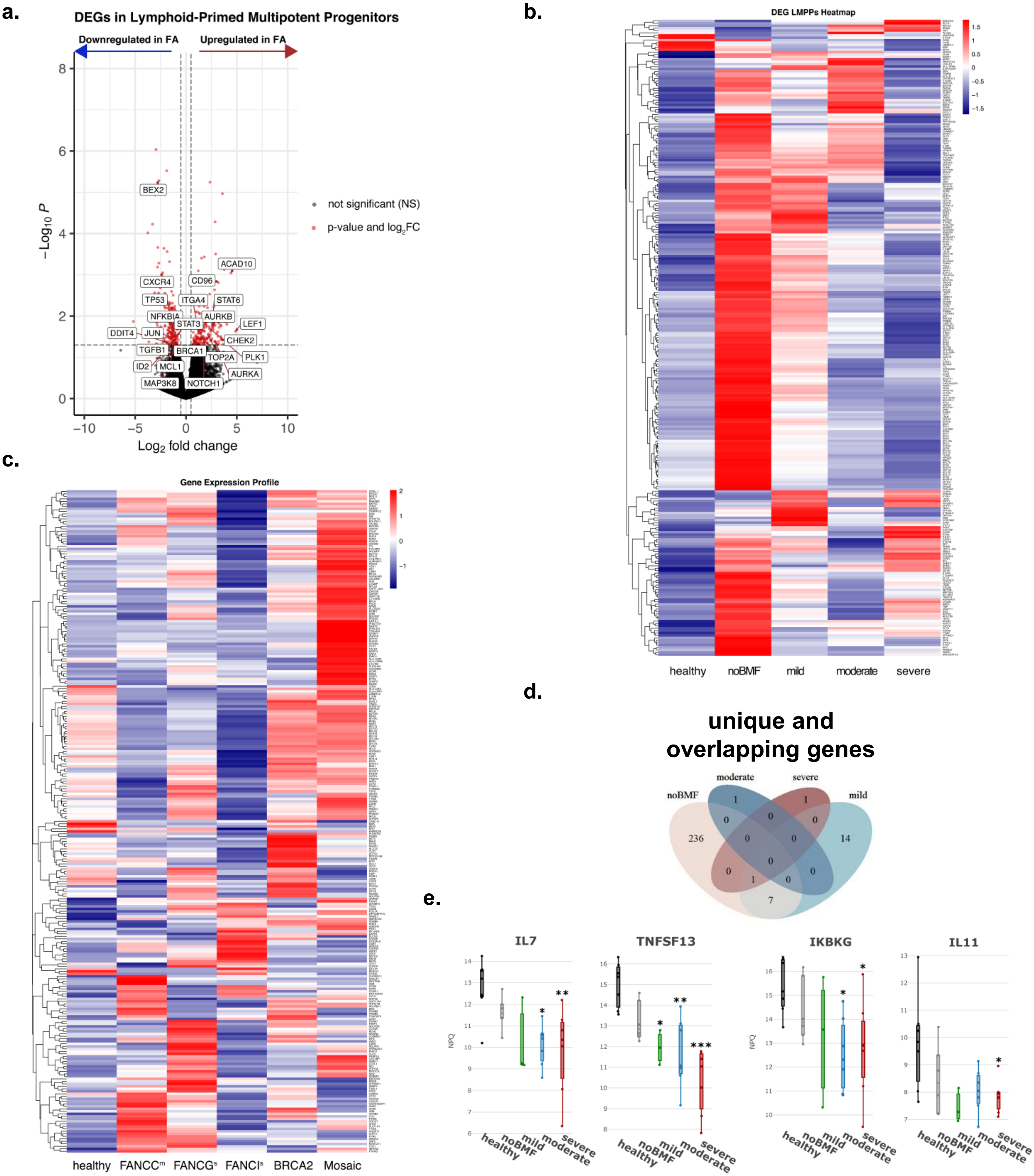


**Supplemental Figure 9: Early transcriptomic changes in lymphoid multipotent progenitors across FA cytopenia severity. a.** Volcano plot of differentially expressed genes (DEG) in LMPPs showing upregulated cell cycle regulators, lineage-specific transcription factors, and signaling molecules. Genes listed reached nominal $P<0.05$ but most were not significant after correction for multiple testing and are shown as exploratory candidates. **b.** Distribution of unique differentially expressed genes across FA progression groups, highlighting early changes in the no bone marrow failure (noBMF) group and **c.** expression of these progression-associated genes across other FA genotypes in LMPPs. **d.** Number of unique and overlapping transcriptomic changes between FA-A cytopenia stages. **e.** Expression of BM microenvironment factors supporting lymphopoiesis across FA disease progression. NPQ as normalized protein quantification. Superscript m=moderate, s=severe cytopenia. Mosaic patient had FANCA genotype with mild cytopenia.

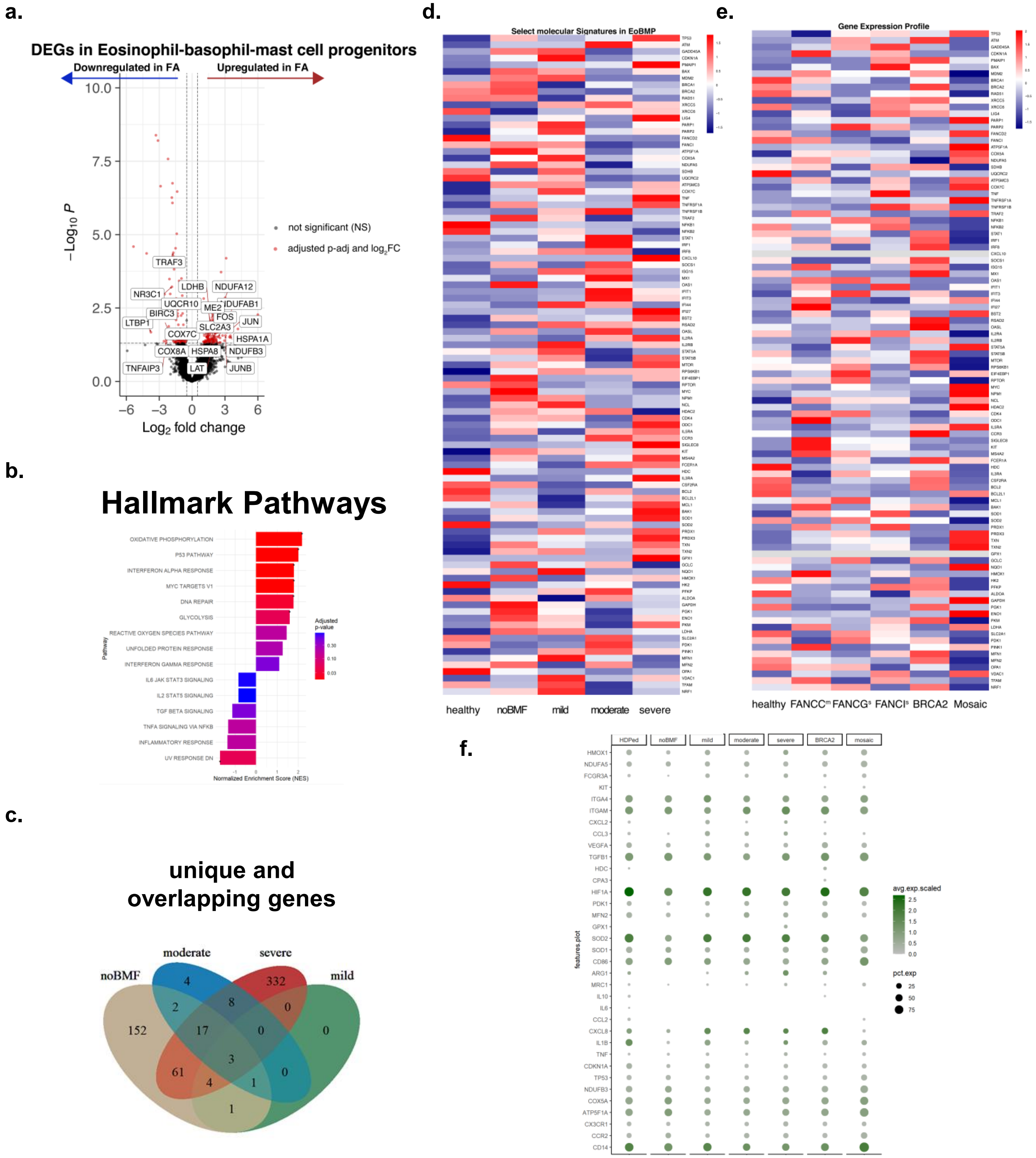



**Supplemental Figure 10: Transcriptional remodeling in eosinophil-basophil-mast cell progenitors across FA cytopenia severity. a-b.** Differential gene expression analysis and pathway enrichment in EoBMPs showing upregulated oxidative phosphorylation, p53 pathway, interferon alpha response, and DNA repair mechanisms. **c.** Venn diagram of differentially expressed genes across FA severity groups in EoBMPs. **d.** Heatmap of selected genes across disease progression between FA-A cytopenia stages demonstrating dysregulated expression of oxidative phosphorylation components and altered metabolic signatures. **e.** Heatmap displaying expression patterns of genes differentially expressed in FANCA patients (by disease severity) across other FA genotypes. **f.** Expression analysis of EoBMP-specific lineage markers, adhesion molecules, and inflammatory mediators across disease states. Healthy controls abbreviated HDPed. Superscript m=moderate, s=severe cytopenia. Mosaic patient had FANCA genotype with mild cytopenia.

#### Supplementary Table 3

Gene sets used for module scoring in HSC/MPPs (Figure 5). Except where a complete published gene set is indicated, modules are curated sets of pathway components[44-48] and associated genes and do not directly measure pathway activation. Genes not detected in the dataset were excluded before scoring. All MYC-associated regulator genes are also included in the Notch1 signaling module. Gene symbols follow current HGNC nomenclature (STK11, previously LKB1; COP1, previously RFWD2).

| Module Scores (Figure 5) | # of genes included | Genes |
| --- | --- | --- |
| **Apoptosis regulators** | 19 | *AIFM1, APAF1, BAD, BAX, BCL2, BCL2L1, BID, BIRC2, BIRC3, CASP3, CASP8, CFLAR, CYCS, MCL1, PARP1, PMAIP1, TNFSF10, TP53, XIAP* |
| **Glycolysis and oxidative phosphorylation** | 18 | *HK2, PFKP, ALDOA, GAPDH, PGK1, ENO1, PKM, LDHA, NDUFS1, NDUFS2, NDUFA1, NDUFB2, SDHB, UQCRC1, UQCRC2, COX4I1, ATP5F1A, ATP5F1B* |
| **Metabolic regulators (fatty-acid oxidation, autophagy, mitochondrial)** | 21 | *MT-CO2, MT-CO1, COX4I1, ATP5F1A, COX5A, LDHA, NDUFB10, HADHA, SQSTM1, CPT1A, PKM, MAP1LC3B, ATG7, ACADM, ATG5, ACSL1, ACADVL, LAMP1, UQCRC1, PFKL, BECN1* |
| **Translation machinery (ribosomal proteins and initiation factors)** | 14 | *RPS6, RPS3, RPL11, RPL5, RPL23, EIF4A1, EIF3D, EIF2S3, EIF3A, EIF2S2, EIF4E, EIF3B, EIF2S1, EIF4G1* |
| **JAK-STAT pathway components** | 13 | *JAK1, JAK2, JAK3, STAT1, STAT2, STAT3, STAT4, STAT5A, STAT5B, STAT6, PIAS1, SOCS2, SOCS3* |
| **MAPK pathway components** | 14 | *BRAF, GRB2, KRAS, NRAS, RAF1, SOS1, MAP2K1, MAP2K2, MAP3K1, MAP3K5, MAPK1, MAPK3, MAPK8, MAPK14* |
| **EGFR components (ligands, receptors and response genes)** | 15 | *EGF, AREG, TGFA, HBEGF, BTC, EREG, EPGN, EGFR, ERBB2, ERBB3, EGR1, DUSP1, DUSP6, FOSL1, MYC* |
| **NOTCH1 signaling components** | 48 | *ADAM10, ADAM17, APH1A, APH1B, ARRB1, ARRB2, CCNC, CDK8, CREBBP, CUL1, EP300, FBXW7, HDAC1, HDAC2, HDAC3, HDAC4, HDAC5, HDAC7, HDAC8, HDAC9, HIF1A, ITCH, KAT2B, MAML1, MAML2, MAML3, MIB1, MYC, NBEA, NCOR1, NCOR2, NCSTN, NOTCH1, NUMB, PSEN1, PSENEN, RBPJ, RBX1, RPS27A, SKP1, SNW1, TBL1X, TBL1XR1, TLE3, TLE4, UBA52, UBB, UBC* |
| **MYC-associated regulators** | 10 | *NOTCH1, RBPJ, MAML1, MAML2, MAML3, SNW1, CREBBP, EP300, KAT2B, MYC* |
| **p53-dependent G1 DNA damage response** | 53 | *ADRM1, ATM, CCNA1, CCNA2, CCNE1, CCNE2, CDK2, CDKN1A, CDKN1B, CDKN2A, CHEK2, COP1, MDM2, MDM4, PCBP4, PHF20, PSMA1, PSMA2, PSMA3, PSMA4, PSMA5, PSMA6, PSMA7, PSMB1, PSMB2, PSMB3, PSMB4, PSMB5, PSMB6, PSMB7, PSMC1, PSMC2, PSMC3, PSMC4, PSMC5, PSMC6, PSMD1, PSMD2, PSMD3, PSMD6, PSMD7, PSMD8, PSMD11, PSMD12, PSMD13, PSMD14, RPS27A, SEM1, TP53, UBA52, UBB, UBC, ZNF385A* |
| **G0/quiescence-associated genes** | 17 | *CDKN1A, CDKN1B, CDKN1C, RB1, FOXO1, FOXO3, FOXO4, MXI1, BTG1, SPRY2, STK11, HES1, TXNIP, SOCS3, TOB1, SKP2, ZFP36* |

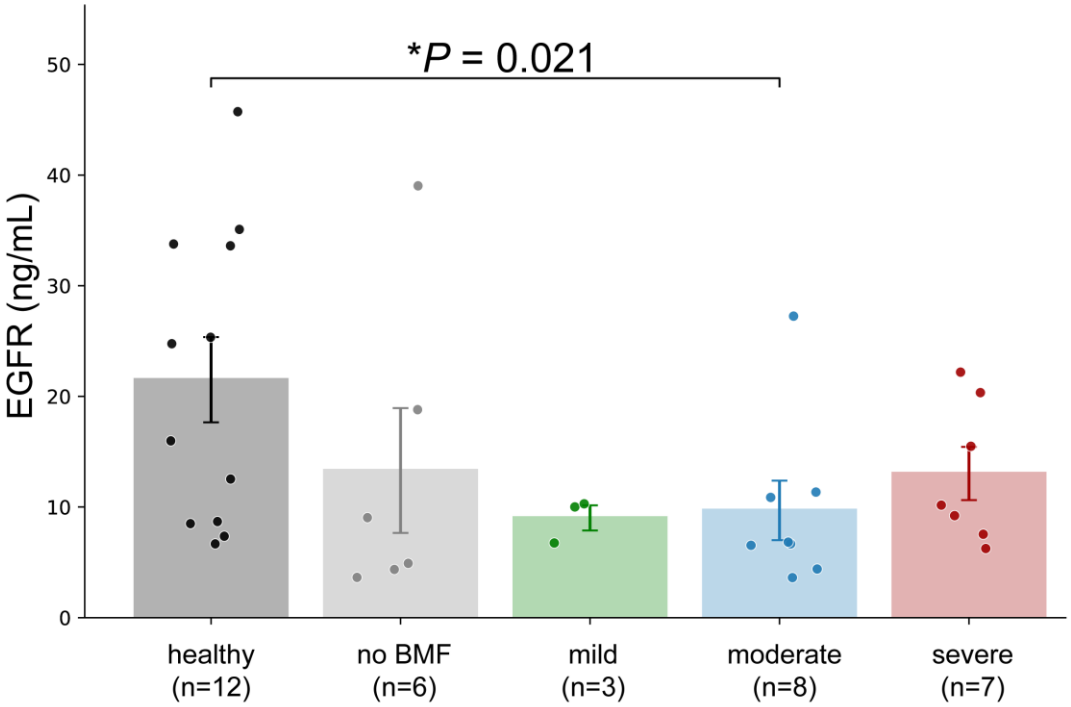


**Supplemental Figure 11: Quantification of soluble EGFR in BM plasma.** Soluble EGFR (sEGFR) protein levels were measured in BM plasma from healthy controls (n=12) and FA patients stratified by cytopenia severity (no BMF (n=6); mild (n=3); moderate (n=8); severe (n=7)) using a multiplexed Luminex immunoassay. Bars represent mean ± SEM; individual data points represent individual patient samples. sEGFR was significantly reduced in patients with moderate cytopenia compared to healthy controls ($*P = 0.021$).

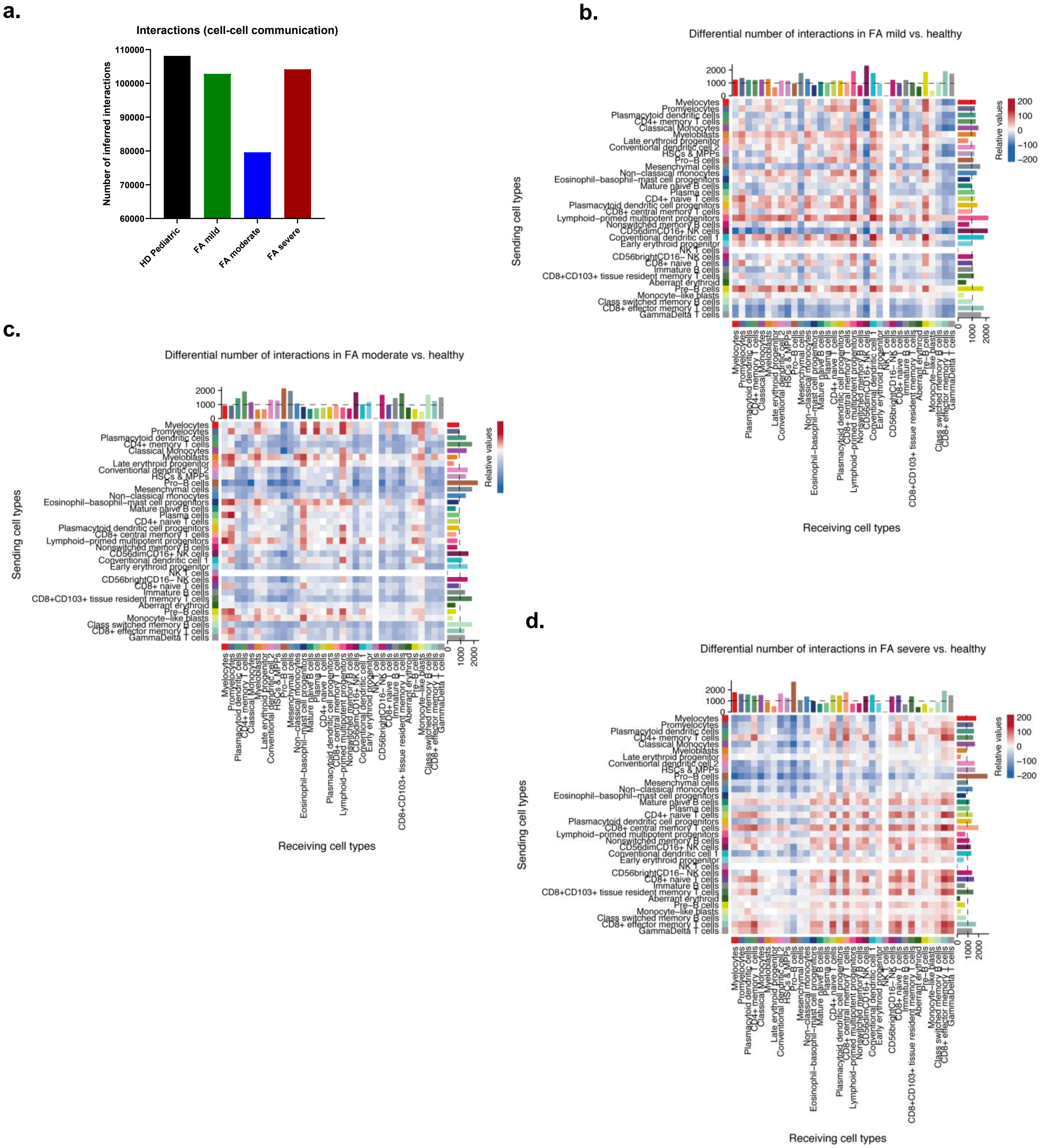


**Supplemental Figure 12: Global alterations in intercellular communication networks across FA cytopenia severity compared to healthy controls. a.** Graph showing the total number of predicted intercellular interactions in healthy controls compared with FA patients at different severity stages (mild, moderate, severe BMF). **b-d.** Heatmap showing changes in differential number of calculated probable interaction between major cell populations across conditions. Colored tiles indicate significant increases or decreases relative to healthy marrow.

**a.**

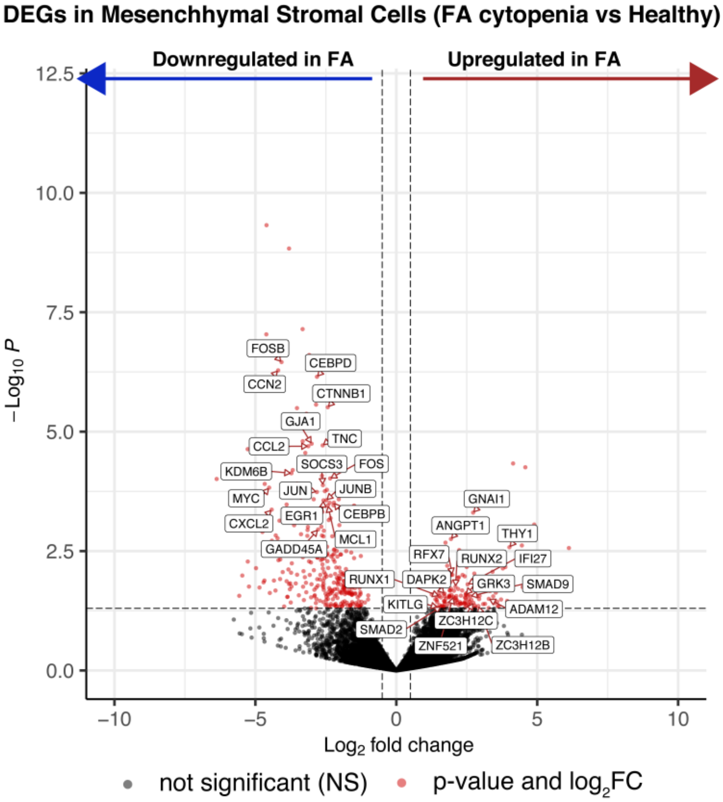


**b.**

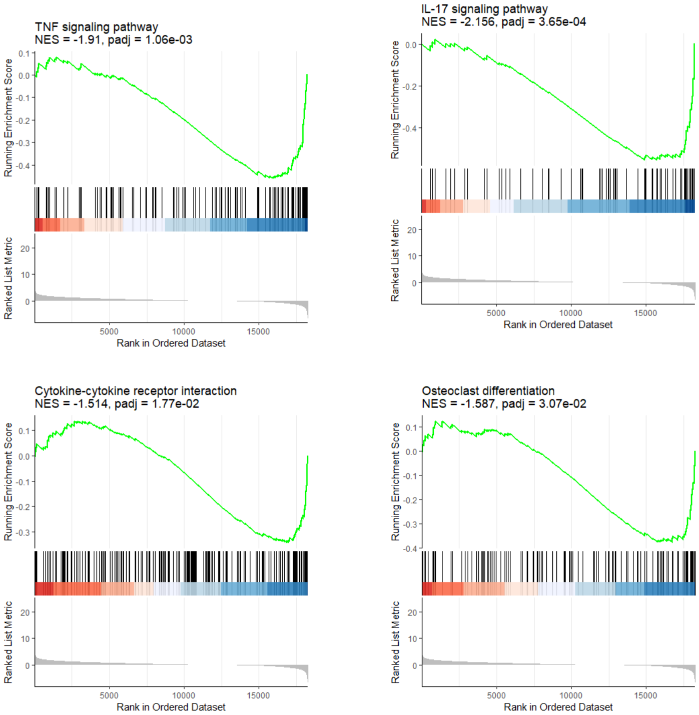


**Supplemental Figure 13: Differential transcriptional programs in mesenchymal stromal cells (MSCs) from FA patients with cytopenia compared to healthy controls. a.** Volcano plot of differentially expressed genes in mesenchymal stromal cells (MSCs) comparing FA cytopenia patients (mild, moderate and severe) to healthy controls. **b.** Gene set enrichment analysis of microenvironmental pathways in MSCs from FA cytopenia versus healthy.

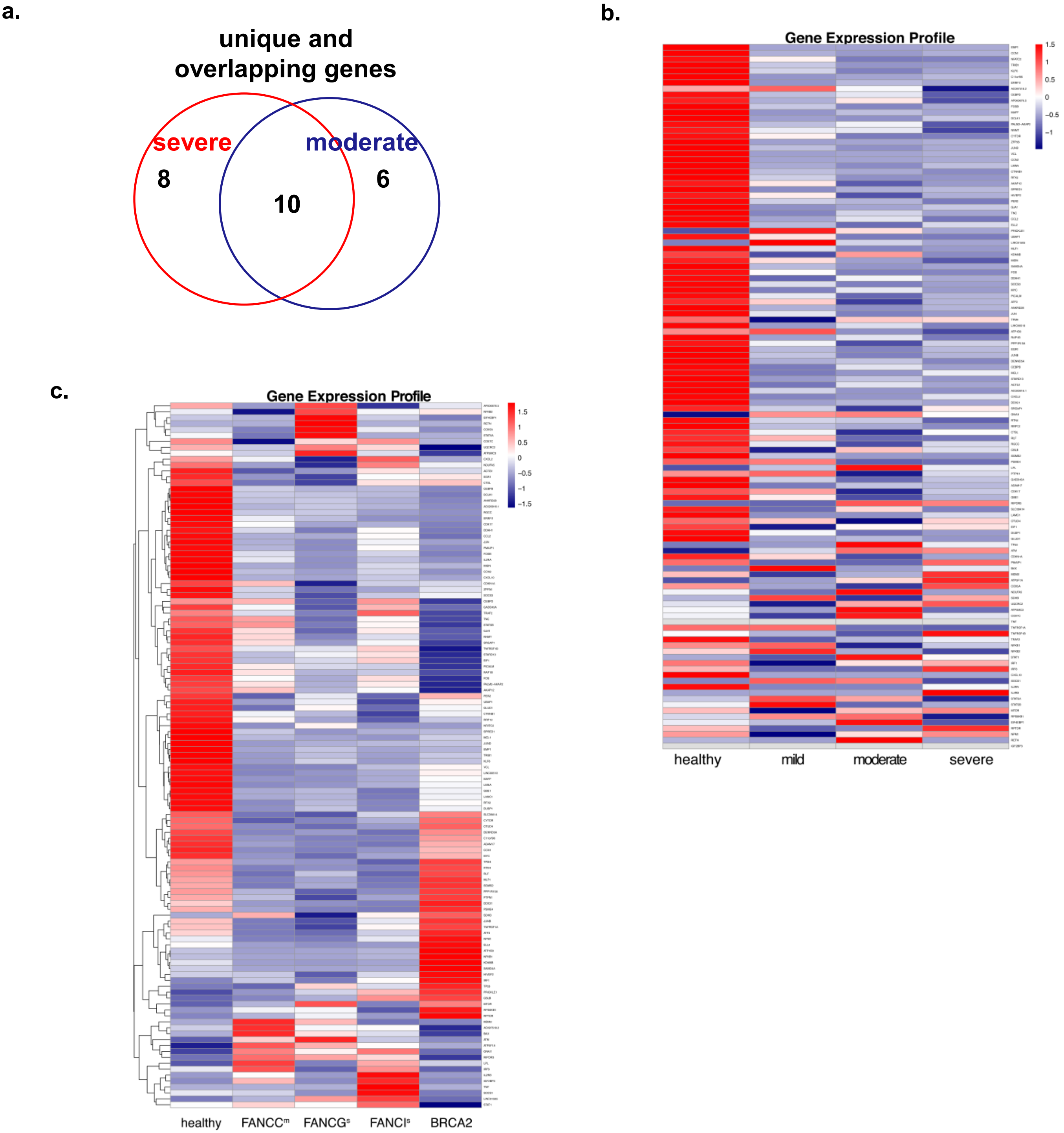



**Supplemental Figure 14: Distinct transcriptional patterns in MSCs from FA patients with varying cytopenia severity and FANC mutations compared to healthy controls. a.** Venn diagram of differentially expressed genes in moderate and severe groups. Mild cytopenia group did not show significantly DEGs. **b.** Heatmap showing gene expression pattern between FA-A cytopenia stages and **c.** expression of these genes across other FA genotypes in the MSC subset. Superscript m=moderate, s=severe cytopenia.

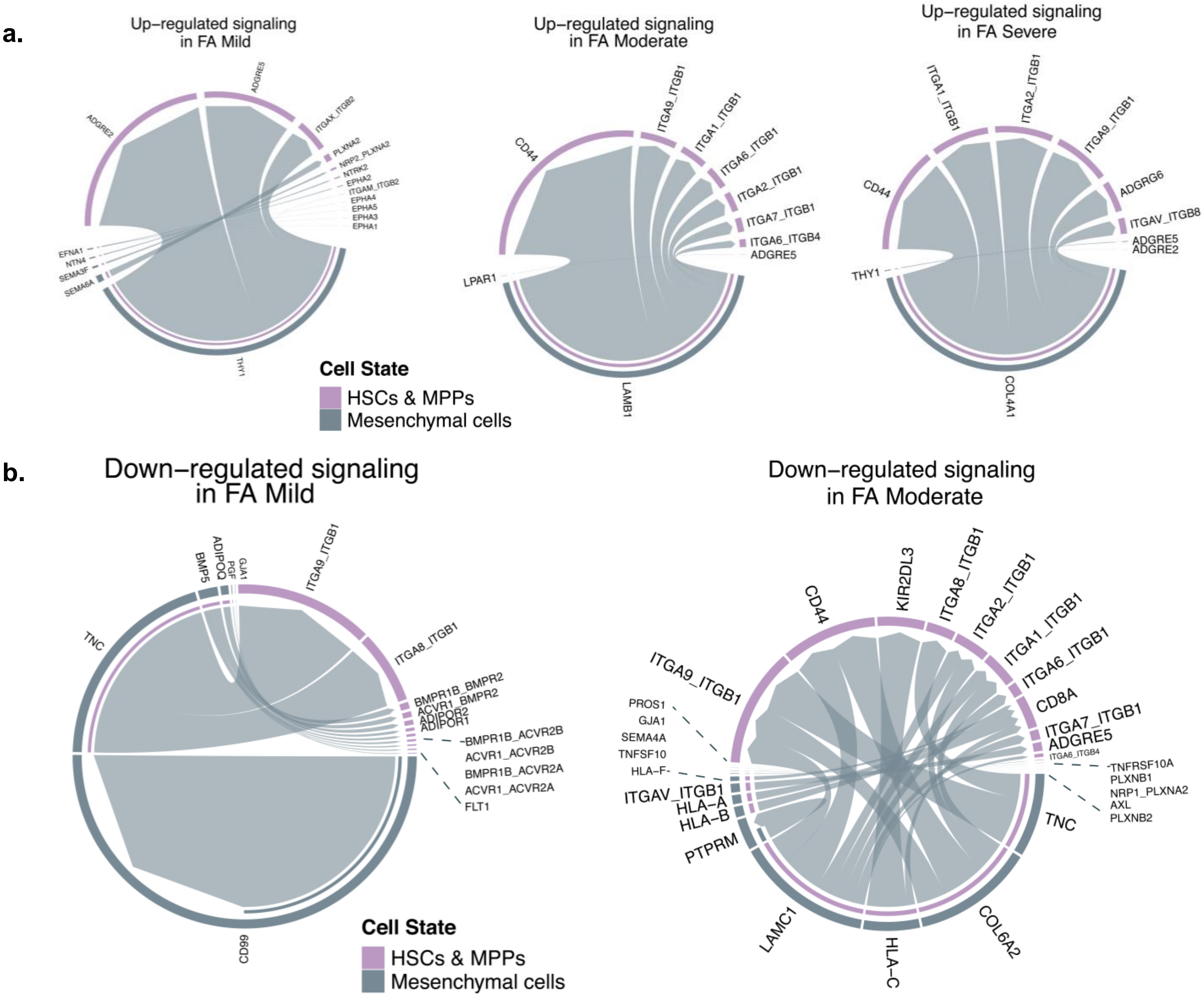



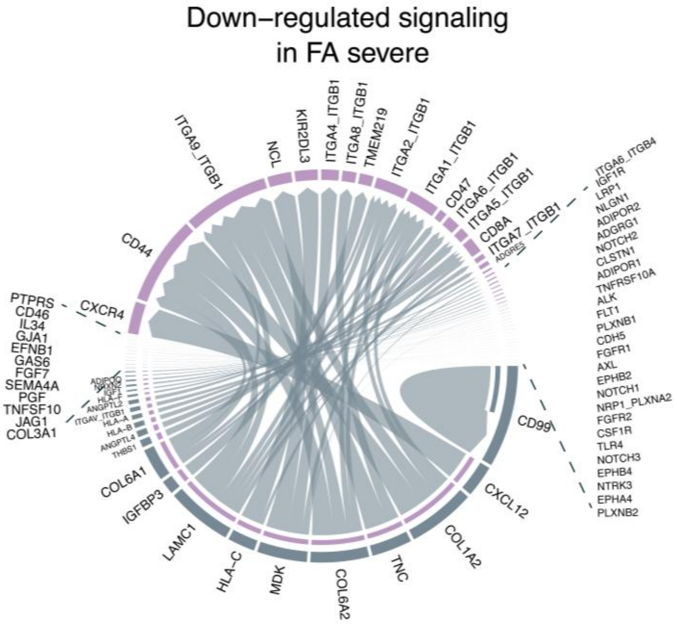



**Supplemental Figure 15: Inferred MSC-HSC/MPP ligand-receptor interactions reveal altered communication across FA cytopenia severity. a.** Upregulated and **b.** downregulated signaling ligand-receptor pairs were derived from differential expression analysis between healthy and FA cytopenia groups (mild, moderate, or severe) for each cell group. Up- or down-regulation was determined based on fold change of ligands in the sender cells (MSCs) and receptors in the receiver cells (HSC/MPPs). Communication interaction probabilities are visualized using chord diagrams.
